# Temporal dynamics of transcriptome reprogramming in host and pathogen during infection of lettuce (*Lactuca sativa*) by the fungal pathogen *Sclerotinia sclerotiorum*

**DOI:** 10.64898/2026.12.21.775715

**Authors:** Elspeth Ransom, Adam Talbot, Harry Pink, Maria Pattichis, Richard Hickman, Charlotte Rich-Griffin, Alison Jackson, Andrew Taylor, Sascha Ott, John P. Clarkson, Katherine Denby

## Abstract

The fungal pathogen, *Sclerotinia sclerotiorum,* infects a wide range of crops including canola, sunflower, soybean, peanuts, leafy and root vegetables. Disease incidence is highly dependent on environmental conditions exacerbated by the accumulation of sclerotia in the soil. Crop losses can be significant with current control relying on repeated application of fungicides. Economic and environmental pressures make the development of crop cultivars with increased resistance to this pathogen an attractive proposition.

Lettuce is the highest value leafy vegetable grown in the UK and is highly susceptible to *S. sclerotiorum*. Here we provide a comprehensive temporal analysis of gene expression changes in host and pathogen during *S. sclerotiorum* infection of lettuce identifying conserved and novel responses. Host gene expression changes occurred in discrete phases, with the vast majority of transcriptional reprogramming occurring prior to any visible lesions. Sequential activity of different transcription factor families was detected, along with enrichment of pairs of DNA binding motifs in functionally related genes, providing key insight into the timing and regulation of plant defence. Known virulence genes in *S. sclerotiorum* were upregulated, some transiently, with evidence for fine-tuning of the pathogen transcriptome in a host specific manner. Understanding the dynamics and mechanisms underlying pathogen virulence and host immunity is key for strategies to improve disease control.

## Introduction

*Sclerotinia sclerotiorum* (Lib.) de Bary is a highly destructive fungal pathogen capable of causing devastating crop losses globally. It infects a broad range of more than 400 plant species, causing the formation of white mould and water-soaked lesions eventually leading to whole plant collapse (Boland and Hall, 1994; Bolton et al., 2006; Kan, 2006). The production of sclerotia survival structures, which are able to persist during unfavourable conditions and overwinter in the soil, ensures long term existence of the disease making it hard to control (Bolton et al., 2006).

In the UK, lettuce losses of up to 50% have been reported as a result of *S*clerotinia disease (Young et al., 2004) with the main approach to management through repeated application of fungicides (current groups of actives include triazole demethylation inhibitors, succinate dehydrogenase inhibitors and strobilurins)(Boldizsár et al., 2026) to prevent the spread of *S. sclerotiorum* ascospores. However, this approach is becoming unsustainable, with both economic, environmental and human health drawbacks (Parra et al., 2025). Understanding the relationship between pathogen virulence and host immunity is key for improving control.

Members of the *Sclerotinia* genus are commonly reported as possessing a necrotrophic lifestyle (Hegedus and Rimmer, 2005), however, more recent understanding of their infection strategies suggests that they may exhibit biotrophic-like characteristics during early infection (Kabbage et al., 2015). *S. sclerotiorum* infects its wide range of host plants by secreting toxins, plant cell wall degrading enzymes (PCWDEs), and small secreted effector proteins, the action of which culminates in the death of the plant cell, through the pathogen’s direct destructive action or through the triggering of plant cell death pathways (Hossain et al., 2023). *S. sclerotiorum* virulence is highly dependent upon oxalic acid, which acts both to suppress host oxidative bursts and use them to its advantage to induce programmed cell death and alter the redox balance in host cells (Cessna et al., 2000; Govrin and Levine, 2000; Williams et al., 2011). During infection, *S. sclerotiorum* secretes an arsenal of PCWDEs, including carbohydrate active enzymes (CAZymes), to degrade plant cell wall components enabling entry and access to nutrients for continued colonisation (Riou et al., 1991). Numerous putative effectors were predicted *in silico* within the *S. sclerotiorum* genome (Derbyshire et al., 2017; Guyon et al., 2014), and several have now been shown *in planta* to contribute to *S. sclerotiorum* infection, including SsITL, which inhibits phytohormone accumulation during early infection (Tang et al., 2020), SsCVNH, which inhibits the induction of pattern-triggered immunity (PTI) (Ma et al., 2024), and SsPEIE, which inhibits early immunity by binding plasma membrane proteins (Liu et al., 2024).

Plant immunity to pathogens is provided via PTI, triggered by recognition of microbe-associated molecular patterns (MAMPs) by pattern recognition receptors (PRRs), and effector-triggered immunity (ETI) leading to the initiation of a range of defence mechanisms including remodelling of the cell wall, generation of reactive oxygen species (ROS), initiation of the hypersensitive response, secondary metabolite generation, hormonal signalling, and production of pathogenesis related proteins (Jones and Dangl, 2006). More recent models reflect the interaction between PTI and ETI (Cook et al., 2015) but core components of plant defence include pathogen detection, with multiple receptor-ligand interactions occurring simultaneously, alongside pathogen evasion, or suppression, of plant defence. Chitin, a key component of fungal cell walls, is detected by a complex of the LYK5 and CERK1 receptors (Cao et al., 2014) with the leucine-rich repeat (LRR)–receptor-like kinase (RLK) LIK1 and the receptor-like cytoplasmic kinase PBL27 connecting extracellular chitin perception to intracellular MAPK signalling (Le et al., 2014; Yamada et al., 2016). Fungal endopolygalacturonases are recognised by extracellular receptors (L., Zhang et al., 2013), as well as oligogalacturonides, the damage associated molecular patterns (DAMP) derived from plant cell wall degradation during infection (Wang et al., 2019). The *S. sclerotiorum* specific protein SCLEROTINIA CULTURE FILTRATE ELICITOR 1 (SCFE1) triggers Arabidopsis immune responses through binding the receptor-like protein 30 (RLP30), with *rlp30* mutant plants exhibiting enhanced susceptibility (W., Zhang et al., 2013). ETI requires detection of pathogen effector molecules by intracellular nucleotide-binding site leucine-rich-repeat (NB-LRR) receptor (NLR) proteins in a gene-for-gene manner (Jones and Dangl, 2006). To date no NB-LRR and effector combinations have been characterized to confer resistance to *S. sclerotiorum*.

Resistance against necrotrophic pathogens is usually polygenic and quantitative, with several genes having small-to-medium effects on resistance (Corwin and Kliebenstein, 2017; Pink et al., 2022). This quantitative resistance has been seen to result from variation in any aspect of plant immunity including extracellular and intracellular receptors, phosphorylation and calcium signal transduction, phytohormone accumulation and signaling, metabolism and transcriptional regulation (Gou et al., 2023). A wide range of TFs regulate plant defence with notable examples from the WRKY, AP2/ERF, NAC and MYB families. In Arabidopsis there is extensive evidence for the role of *AtWRKY33, AtWRKY28,* and *AtWRKY75* in resistance to *S. sclerotiorum* and *B. cinerea,* a related necrotrophic fungal pathogen (Chen et al., 2013; Zheng et al., 2006). ERF1 and ORA59 are members of the IX (B-3) clade of AP2/EREBP TFs and enhance resistance to necrotrophic pathogens including *B. cinerea* (Berrocal-Lobo et al., 2002; Pre et al., 2008), whilst the NAC TF ATAF1 is a negative regulator of defence against necrotrophic and bacterial pathogens, including *B. cinerea* (Wang et al., 2009). MYB108, originally named BOTRYTIS-SUSCEPTIBLE1 (BOS1) is also a negative regulator of *B. cinerea* defence in Arabidopsis (Cui et al., 2022). Transcriptional re-programming leads to the activation of a suite of defence responses, such as the accumulation of antimicrobial specialised metabolites, like camalexin, and increased expression of defensins and pathogenesis related (PR) genes (Bennett and Wallsgrove, 1994; Loon et al., 2006). Co-expression of a PR chitinase gene from *Trichoderma atroviride* with a defensin gene from radish (*Raphanus sativus*) has been shown to increase resistance in *B. napus* to *S. sclerotiorum* (Zarinpanjeh et al., 2016).

Transcriptional reprogramming is a core component of the plant biotic stress response, with TFs functioning in complex, integrated regulatory networks during defence (Tsuda and Somssich, 2015). This study examines the transcriptome of lettuce (*Lactuca sativa cv.* Saladin) and *Sclerotinia sclerotiorum* (isolate P7) over time during an infection of detached leaves. We generated high resolution RNA sequencing data capturing gene expression changes of the host and the pathogen simultaneously every 3 hours from 9 to 42 hours post initial infection. The use of time series transcriptomics has been used to understand the defence response to *S. sclerotiorum* of other plants, such as *B. napus* (Wu et al., 2016), sunflower (Fass et al., 2020), and pea (*Pisum sativum L.*) (Chang et al., 2018), and also to understand the mechanisms of pathogen virulence on *B. napus* (Seifbarghi et al., 2017). One study profiled 3 time points after infection of lettuce but used mycelial plugs as inoculum and time zero as a control rather than mock-inoculation (Tang et al., 2023). Our experiment uses *S. sclerotiorum* ascospores as inoculum (the main natural route of infection), mock-inoculation at every time point and a high temporal resolution. Furthermore, the temporal aspect of our data allowed dissection of the timing and order of pathogenicity mechanisms in *S. sclerotiorum* and lettuce defence processes, and identification of specific and conserved defence responses during necrotrophic fungal attack.

## Results

### High resolution time series expression profiling captures gene expression changes in lettuce (host) and *Sclerotinia sclerotiorum* (pathogen) following infection

Dual RNA-sequencing was performed on mock-inoculated and *S. sclerotiorum-*inoculated lettuce leaves to analyse both host and pathogen gene expression levels during early infection. RNA was extracted from leaf discs covering the site of inoculation at 3 h intervals from 9 to 42 hours post infection (hpi), i.e. 12 time points, with three independent samples per treatment at each time point. Samples from mock-inoculated leaves were collected at the same time points. Initial browning under the spore droplet was visible on infected leaves by 42 hpi (Figure 1a). *S. sclerotiorum* growth in the lettuce leaves is evident from increasing *S. sclerotiorum* transcript abundance throughout the time series (Figure 1b). We captured initial germination and growth of *S. sclerotiorum,* as well as a lag phase in growth (starting around 33 hpi) which could be attributed to initial plant defences impeding pathogen growth.

**Figure 1:**
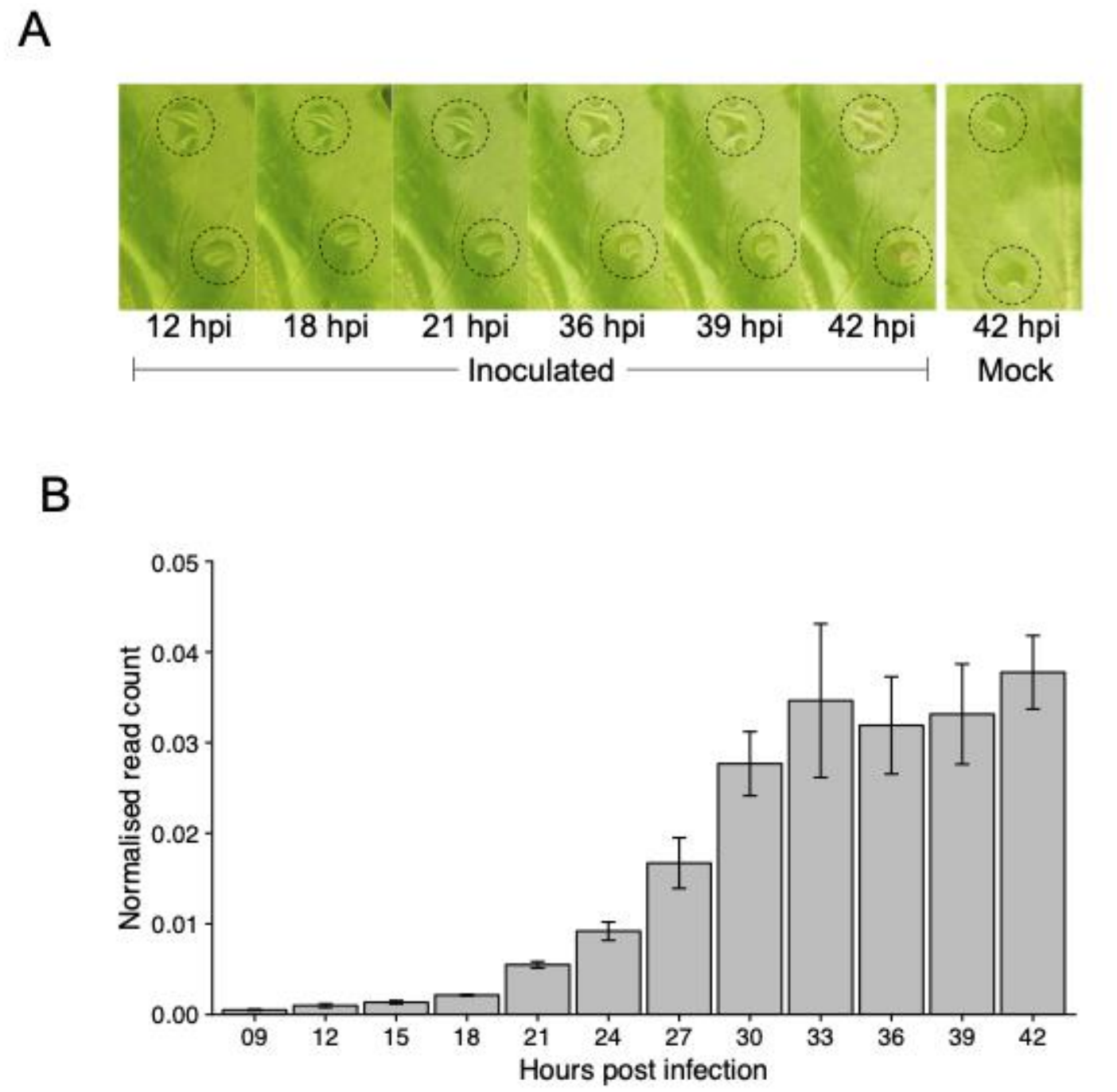
*S. sclerotiorum* infection progression during the time series. (A) *S. sclerotiorum* lesion progression during the time series. Two lettuce leaves are shown; one was inoculated with a 10 µL droplet of S*. sclerotiorum* spores (1×10^5^ per mL^-1^ 50% potato dextrose broth) and the other mock inoculated (50% potato dextrose broth). Selected time points are shown for the *S. sclerotiorum* inoculated leaf to demonstrate disease progression. By 42 hpi browning was observable at the infection site. At 42 hpi, the mock inoculated leaf showed no change or lesion development during the time series. Dashed circles indicate the area of tissue harvested for transcriptome analysis with both these leaves sampled at 42 hpi. Hpi = hours post inoculation. (B) The number of reads mapping to the *S. sclerotiorum* genome increases during the course of infection. The mean *S. sclerotiorum* read count in infected samples normalised against the total number of reads (lettuce and *S. sclerotiorum*) within each sample is shown. Bars indicate ± standard error of the mean (n=3).

A total of 1.9 billion pairs of reads mapped to the lettuce or *S. sclerotiorum* genomes over the time series, with an average of 80.3 million per time point/treatment combination (Supplementary Table 1). Approximately 59% (22,455) of predicted lettuce genes (Reyes-Chin-Wo et al., 2017), and 68% (7587) of predicted *S. sclerotiorum* genes (Derbyshire et al., 2017) were captured (above the threshold of at least 10 reads at one time point) (Supplementary Table 2). Principal component analysis of the lettuce gene expression data across the time series showed that the primary sources of variability within the lettuce transcriptome could be attributed to the progression of infection (40% of variance), and circadian and/or diurnal rhythms (13% of variance)(Supplementary Figure 1). We determined lettuce genes differentially expressed between the mock-inoculated and *S. sclerotiorum*-infected samples over time using Limma-voom and maSigPro R packages (Nueda et al., 2014; Ritchie et al., 2015). This identified a total of 6446 differentially expressed lettuce genes (DELGs)(Supplementary Table 3), including 473 transcription factors (TFs), which represents 17% of predicted TF genes within the genome (Reyes-Chin-Wo et al., 2017). Of these DELGs, 4346 were upregulated and 2100 downregulated during infection.

To identify differentially expressed *S. sclerotiorum* genes (DESGs), infected sample time points were divided into early (12 hpi to 21 hpi), middle (24 hpi to 36 hpi) and late (39 hpi and 42 hpi) groups. The initial 9 hpi sample was removed from the analysis due to very low *S. sclerotiorum* read counts (<50,000 reads), as were genes with <300 total reads across the time series for additional stringency. DESeq2 size factoring was carried out upon *S. sclerotiorum* reads separately on samples 12 – 36 hpi (early to middle) and samples 24 – 42 hpi (middle to late). The expression profiles of pathogen housekeeping genes validated this normalisation approach (Supplementary Figure 2). DESeq2 was used to identify *S. sclerotiorum* genes whose expression was differentially regulated between “Early” and “Middle” (E-M DESGs), and “Middle” and “Late” (M-L DESGs) time points. We identified 71 E-M DESGs and 2760 M-L DESGs (Supplementary Table 4), representing 6% and 24% of predicted genome transcripts respectively (Derbyshire et al., 2017).

### Chronology of transcriptome reprofiling reveals key biological processes activated during lettuce defence

The survival of a plant during infection is determined by its ability to detect and quickly respond to the pathogen. We therefore investigated the biological processes that were activated early on in infection, their regulation and the dynamics of this regulation. The time at which each DELG is first differentially expressed between mock and *S. sclerotiorum* inoculated samples was determined and the distribution of time <u>o</u>f first <u>d</u>ifferential <u>e</u>xpression (TOFDE) is shown in Figure 2A. Significant changes in gene expression between mock and infected samples were not detected until 24 hpi onwards, with the number of DELGs gradually increasing until the end of the time series (Figure 2A). However, when looking at the individual gene expression profiles, changes in mRNA level occur before the time the gene becomes statistically significantly differentially expressed (Supplementary Figure 3). We used the DETime algorithm (Yang et al., 2016) to indicate the time at which the expression profile of a gene in infected samples starts to deviate from mock samples, providing a “perturbation time” for each DELG. Global analysis of gene perturbation time indicates that changes in DELG regulation in response to infection occur from 9 hpi onwards, with two clear peaks of altered transcriptional activity at 12 and 24 hpi (Figure 2B). DETime cannot calculate perturbations for the last two time point in a series, hence no genes have a perturbation time of 39 or 42 hpi. We investigated the relationship in timing between the perturbation time, which indicates changes in gene regulation, and the TOFDE, which indicates the time where mRNA levels are significantly different in infected versus mock. Surprisingly, the time between initial gene perturbation and differential expression varies from 3 hours to 33 hours (Figure 2C), suggesting the rate of change in gene expression following perturbation is highly variable, with some genes increasing in expression rapidly relative to mock and others increasing more slowly (Supplementary Figure 4).

**Figure 2:**
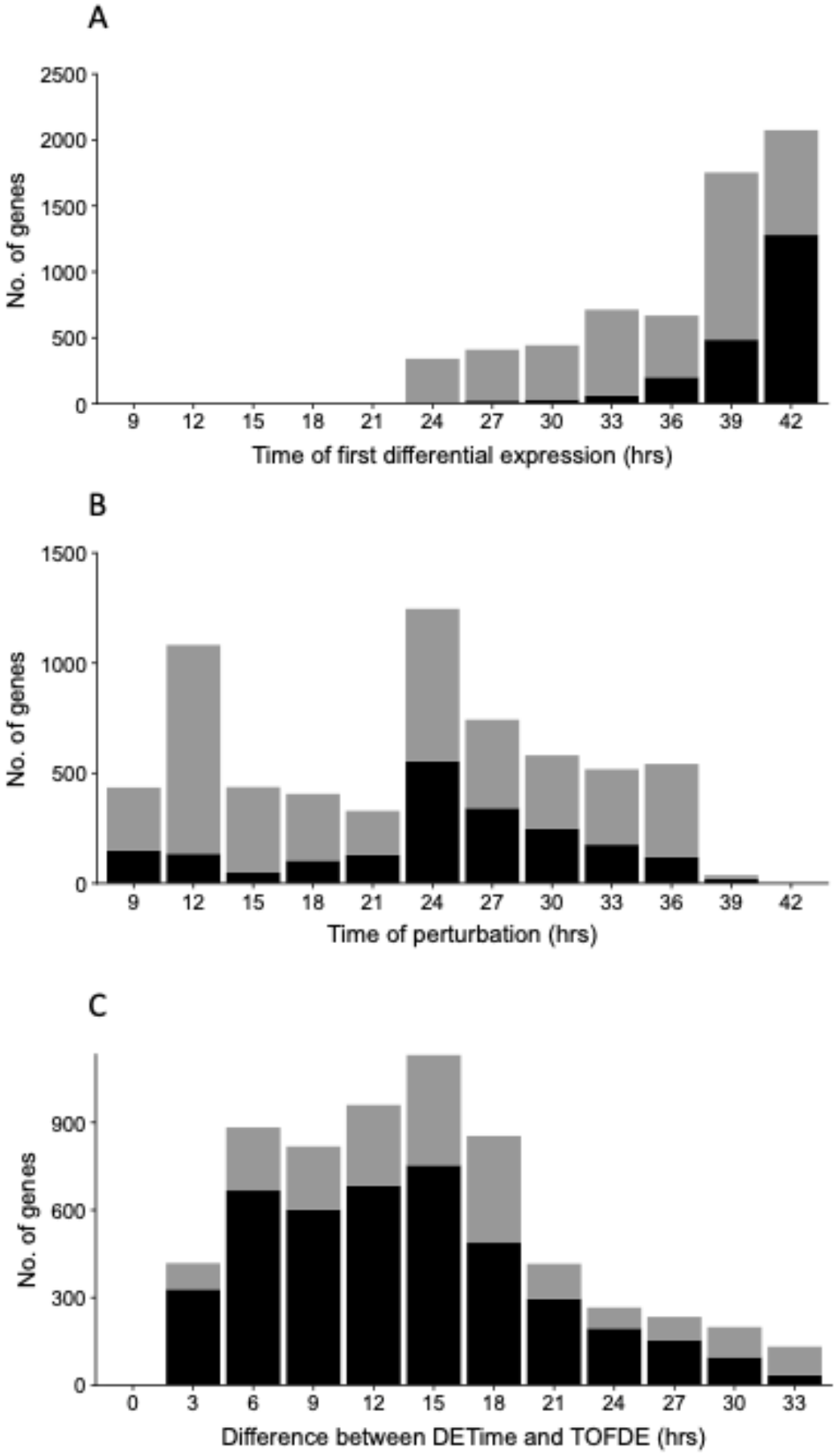
Temporal categorisation of differentially expressed lettuce genes (DELGs) and defence responses. (A) Time of first differential expression (TOFDE) (hours post infection) of *L. sativa* genes differentially expressed during *S. sclerotiorum* infection. (B) Initial time of perturbation (hours post infection) as determined by DETime and (C) Difference between initial time of perturbation and TOFDE for each *L. sativa* gene. Black indicates up-regulated differentially expressed genes, whereas grey indicates down-regulated differentially expressed genes.

We used gene ontology (GO) over-representation within the DETime groupings to investigate the sequence of gene expression during the lettuce defence response and the chronology of biological process activation or repression (Figure 3a). Our sampling resolution of 3 hours was sufficient to delineate changes in gene expression over time and hence identify the chronology of specific biological processes activated or repressed during infection. In up-regulated genes we observe GO term over-representation of “defence responses to fungus” and “responses to chitin” at multiple time points (Supplementary Table 5) indicating general conservation of the lettuce defence response compared to other plants. Perturbation of genes as early as 9 hpi (Figure 2B) demonstrates that initial detection of *S. sclerotiorum* occurs rapidly and probably prior to penetration of the leaf tissue. Genes perturbed at early time points (9 to 12 hpi) were involved in responses to oxidative stress and ROS bursts, as well as signal transduction through cell surface receptors, protein phosphorylation and phytohormones. Production of ROS is a common mechanism used by plants to prevent colonisation of invading pathogens (Shetty et al., 2008), however, this over-representation may also be indicative of oxidative stress being used by *S. sclerotiorum* to aid in infection. Oxalic acid produced by *S. sclerotiorum* has been shown to induce programmed cell death through generating plant ROS, allowing the pathogen to derive nutrients from dead plant material (Kim et al., 2008).

**Figure 3:**
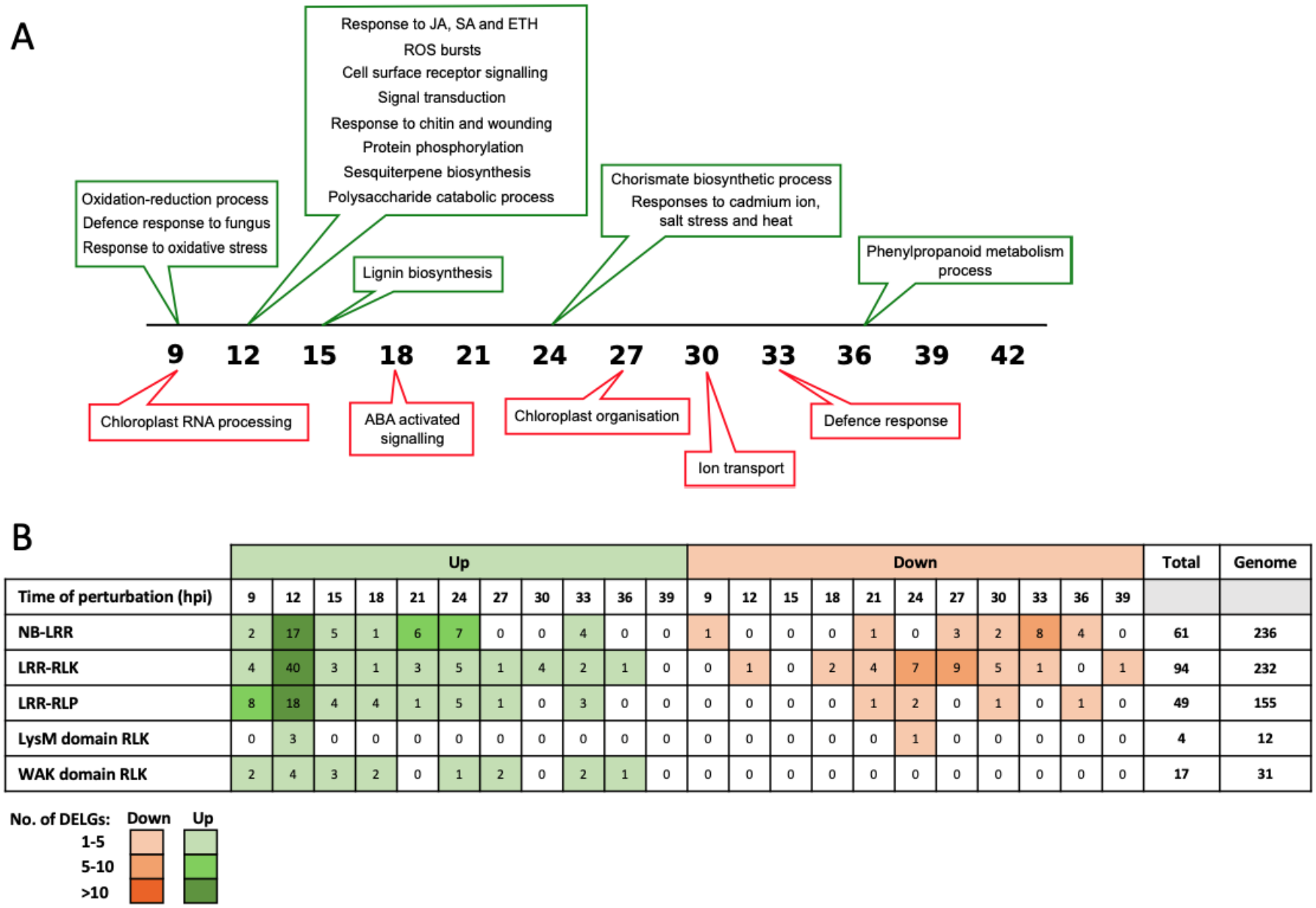
Chronology of lettuce defence response against *S. sclerotiorum*. (A) Selected gene ontology terms significantly over-represented in genes clustered on initial time of perturbation in expression (DETime) following *S. sclerotiorum* infection. Terms over-represented in up-regulated genes are shown in green whereas those in down-regulated genes shown in red. (B) Time of perturbation of differentially expressed lettuce genes with pathogen recognition roles. Numbers in green indicate the number of genes up-regulated, whereas numbers in red indicate the number of genes down-regulated. DELGs: differentially expressed lettuce genes; <u>hpi</u>: hours post inoculation; NB-LRR: Nucleotide-binding leucine rich repeat; LRR-RLK: Leucine rich repeat receptor like kinase; LRR-RLP: Leucine rich repeat receptor like protein; LysM domain RLK: Lysin motif domain receptor-like kinase; WAK domain RLK: wall associated kinase receptor-like kinase. Total – total number of each gene family differentially expressed during *S. sclerotiorum* infection and Genome – total number of each family in the lettuce genome.

Transcriptional upregulation of cell surface PRR receptors, such as *FLS2* and *EFR,* upon detection of MAMPs is commonly seen in response to pathogen detection and thought to enable sustained and tightly controlled activation of basal defence responses (Li et al., 2016). The over-representation of “cell surface receptor signalling” at 12 hpi prompted us to investigate expression of such receptors, as well as intracellular nucleotide binding domain leucine rich repeat proteins (NB-LRRs) which can function as resistance genes. 30% of predicted LRR receptor-like kinases (LRR RLKs) and receptor-like proteins (LRR RLPs) characterized by Christopoulou et al. (2015), along with 25% of annotated NB-LRRs were differentially expressed during infection (Figure 3b). Putative LysM and WAK domain containing RLKs were identified using Hidden Markov Models (HMM) and Pfam domains with similar proportions of genes containing these domains being differentially expressed. Orthologues of chitin-binding PRRs have a DETime of 12 hpi, including a lettuce orthologue of chitin-elicited receptor kinase 1 (CERK1) which plays a role in resistance to *B. cinerea* in Arabidopsis (Liu et al., 2018). Expression of a lettuce orthologue of SOBIR1 is also activated at this time point, along with orthologues of RLPs and SERK4/BKK1 (BAK1-LIKE 1). SOBIR1 is a PRR known to promote *B. cinerea* and *S. sclerotiorum* resistance via recognition of elicitor peptides in coreceptor complexes with BAK1 and RLPs (Albert et al., 2015; Albert et al., 2019; Ono et al., 2020; W., Zhang et al., 2013), with SERK4/BKK1 (BAK1-LIKE 1) having functional redundancy with BAK1 (He et al., 2007; Schoonbeek et al., 2022). The shared perturbation timing of lettuce orthologues for these known pathogen recognition complexes suggests co-regulation of these genes in response to initial pathogen perception. Interestingly, a lettuce orthologue of BIR1 also has a DETime of 12 hpi; BIR1 negatively regulates the SOBIR1-BAK1 interaction (Liu et al., 2016; Ma et al., 2017) indicating coordinated regulation of mechanisms to dampen plant defence responses, potentially balancing effective defence with the physiological impact on the host plant. The majority of up-regulated potential PRRs showed a change in expression by 12 hpi, but additional genes encoding potential receptors continued to be upregulated throughout the time series. Down-regulated receptor genes were fewer in number and exhibited later times of expression perturbation (Figure 3b), perhaps reflecting an attenuation in the defence response.

GO terms related to phytohormone biosynthesis and signaling (specifically ethylene, ET; jasmonic acid, JA; and salicylic acid, SA) were over-represented in up-regulated DELGs (Supplementary Table 5). From 27 hpi significant up-regulation of genes involved in JA biosynthesis was observed, including genes encoding lipoxygenase, allene oxide synthase, allene oxide cyclase and JA carboxyl methyltransferase. The synergistic interplay between JA and ET signalling has been overwhelmingly linked to plant defence against necrotrophic pathogens (Antico et al., 2012). JA signaling is mediated by SCF^COI^ E3 ubiquitin-ligase complexes lifting JAZ protein repression of JA-responsive genes, with distinct downstream branches mediated by MYC2 and AP2/ERF transcription factors, particularly ORA59 and ERF1 (Macioszek et al., 2023). Expression of seven lettuce genes encoding JAZ repressors, as well as the transcription factor MYC2, were upregulated during *S. sclerotiorum* infection, thought to comprise a negative feedback loop to regulate JA responses (Chini et al., 2007; Demianski et al., 2012). Expression of an orthologue of *Arabidopsis Coronatine Insensitive1* (*COI1*) (*Lsat_1_v5_gn_8_12401*) was down-regulated at 42 hpi, which again could reflect potential attenuation of JA signaling as infection progresses. Four lettuce genes with homology to Arabidopsis *ERF1* (*Lsat_1_v5_gn_2_107800*, *Lsat_1_v5_gn_3_121961*, *Lsat_1_v5_gn_2_107780* and *Lsat_1_v5_gn_5_182420*) were upregulated in response to *S. sclerotiorum* infection, but the orthologue of the key JA/ET integrator in Arabidopsis, ORA59, was not differentially expressed in our data.

SA-dependent defence has been more commonly linked to biotrophic pathogen defence however several studies have indicated a role in defence against broad host range necrotrophic pathogens, including *S. sclerotiorum* (He et al., 2023; Tang et al., 2020). Two pathways of biosynthesis of SA in plants have been elucidated (Tian and Feussner, 2025). Significant down-regulation of an orthologue of *ICS2* (*Lsat_1_v5_gn_3_22001*) along with significant up-regulation of 4 orthologues of *PAL1* (*Lsat_1_v5_gn_2_106520, Lsat_1_v5_gn_2_106540, Lsat_1_v5_gn_6_31000, Lsat_1_v5_gn_6_31080*) suggests a role for SA accumulation in lettuce defence response via the PAL pathway.

### Identification of defence-related proteins in lettuce and their regulation during *S. sclerotiorum* infection

Downstream of pathogen recognition and signalling, the expression of genes encoding proteins actively combatting the pathogen and/or activity of the proteins themselves is induced. Few of these active defence proteins have been characterised in lettuce. Here we identified genes in the lettuce genome encoding chitinases, peroxidases, cysteine-rich peptides, polygalacturonase inhibitor proteins (PGIPs) and proteinase inhibitors using HMM and Pfam domain mining (Supplementary Table 6) enabling analysis of their expression during *S. sclerotiorum* challenge (Figure 4).

**Figure 4:**
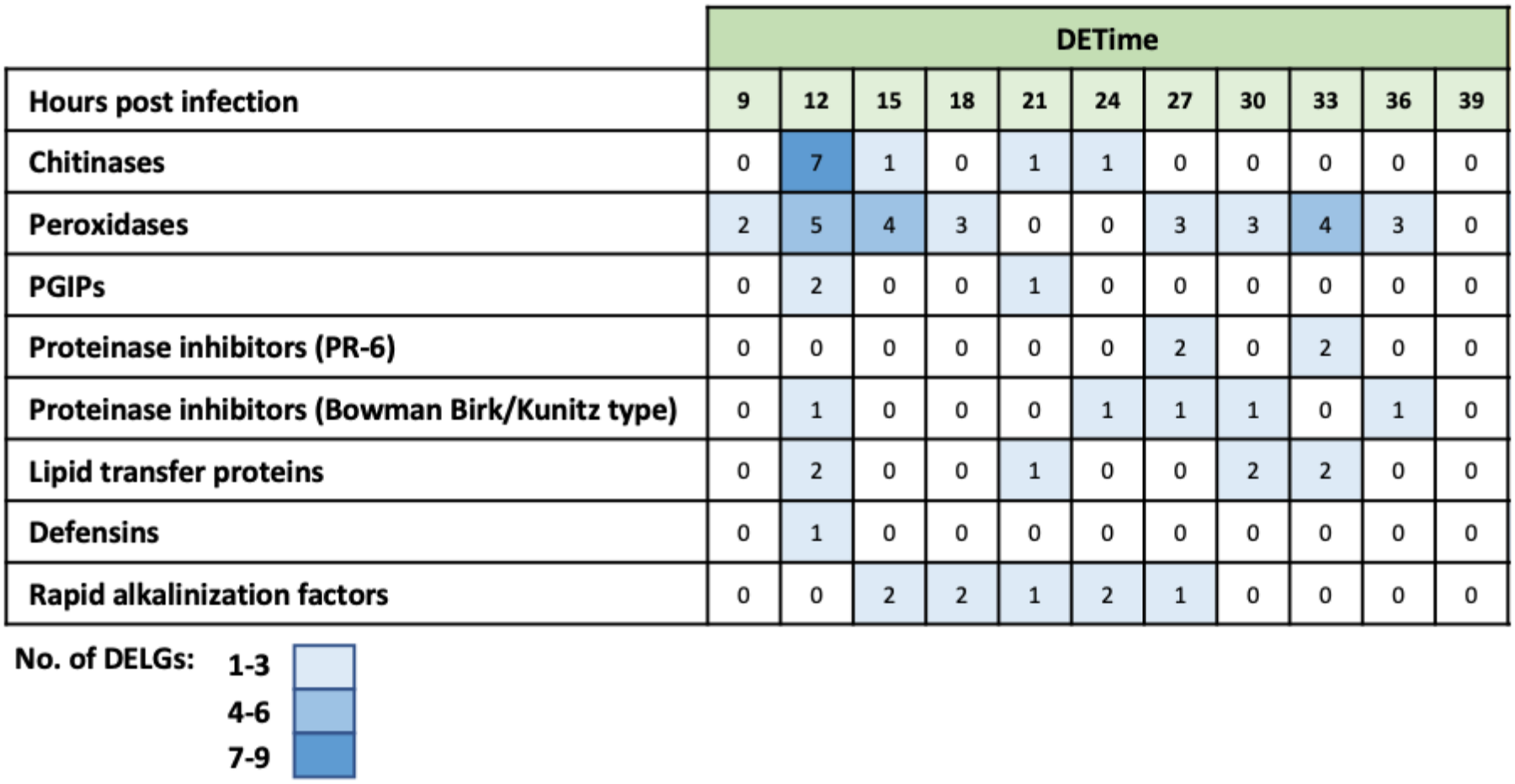
Time of expression perturbation (DETime) for key groups of lettuce genes involved in defence against *S. sclerotiorum*. Numbers indicate the number of genes differentially regulated at that time in hours post inoculation. PGIPs: Polygalacturonase inhibitor protein; PR-6: Pathogenesis related protein family 6.

Homologues of *AtPGIP1* (*Lsat_1_v5_gn_1_71580* and *Lsat_1_v5_gn_9_28061*) and *AtPGIP2* (*Lsat_1_v5_gn_4_140521*), which reduce susceptibility to *B. cinerea* in Arabidopsis when overexpressed (Ferrari et al., 2003), were significantly upregulated early during infection (DETime before 21 hpi) highlighting potential conservation of roles between species. Overexpression of *Brassica napus PGIP2* in Arabidopsis also delayed the onset of symptoms after inoculation with *S. sclerotiorum* (Bashi et al., 2013). 32 genes with potential chitinase activity were identified, of which 10 were significantly upregulated in response to *S. sclerotiorum* infection. Changes in DELG chitinase transcript abundance begin as early as 12 hpi (Figure 4) suggesting that they are some of the first defence molecules to be synthesised upon detection of the fungal pathogen. Of 121 genes encoding peroxidases in lettuce (Supp Table 6), 27 genes were differentially expressed (26 of them upregulated) in two waves, early and late in the time series. This spread of expression activation may reflect their role in a broad range of defence mechanisms including structural cell wall reinforcement, reactive oxygen and nitrogen species (ROS/RNS) metabolism and phytoalexin production (Almagro et al., 2009).

Many small cysteine-rich peptides (CRPs) possess antimicrobial activity. 381 genes with characteristics of CRPs in lettuce were identified using published HMMs for a range of plant CRPs (Silverstein et al., 2007; Zhou et al., 2013) (Supplementary Table 6). Of these 36 are differentially expressed in response to *S. sclerotiorum* infection. Interestingly only a single gene encoding a defensin (from 26 in the genome) and a single gene encoding a thionin (11 in the genome) were differentially expressed. Defensins have been shown to be key in the response of Arabidopsis to fungal pathogens (Lacerda et al., 2014), hence the highly limited differential expression of these was unexpected. Multiple lipid transfer proteins (LTPs) and rapid alkalinization factors (RALFs) were differentially expressed during infection. LTPs are pathogenesis-related proteins with antifungal properties, postulated to offer protection either via biosynthesis of the plant cuticle or by activation and regulation of defence signalling pathway (Finkina et al., 2016). In Arabidopsis LTPs were found to be downregulated during *B. cinerea* infection (Windram et al., 2012), whereas in this study all but one were upregulated, with a spread of timing of differential expression (Figure 4). RALFs are plant peptide hormones which impact on the cellular redox state and pH regulation and are regulated in response to both biotic and abiotic stresses in Arabidopsis and other plant species. Specific RALF peptides have a known role as negative regulators of plant immunity (Stegmann et al., 2017) and consistent with this, several fungal and bacterial phytopathogens secrete RALF peptides to mimic the plant phytohormones and promote infection (Thynne et al., 2017). Of 7 differentially expressed RALF-encoding genes, two were downregulated with the change in expression of the 7 genes happening between 15 and 27 hpi (Figure 4).

A group of genes exhibiting differential expression in the second half of the time series are proteinase inhibitors (PR class 6), known to be involved in disease protection (Loon et al., 2006). BLASTP analysis identified seven genes as serine protease inhibitors, of which four are significantly upregulated from 24 hpi onwards (*Lsat 1 v5 gn 5 186481*, *Lsat 1 v5 gn 3 123420*, *Lsat 1 v5 gn 3 123400*, *Lsat 1 v5 gn 3 122520*) (Figure 4). The UNUSAL SERINE PROTEASE INHIBITOR (UPI) of Arabidopsis, identified as possessing an atypical protein sequence, plays a role in resistance to *B. cinerea* and *Alternaria brassicicola* but not to *Pseudomonas syringae* (Laluk and Mengiste, 2011). Three of the above lettuce genes (*Lsat 1 v5 gn 3 122520, Lsat 1 v5 gn 3 123420*, *Lsat 1 v5 gn 3 123400)* show protein sequence similarity to UPI and are all upregulated during *S. sclerotiorum* infection.

### Coordinated expression of specific transcription factor families drives transcriptional reprogramming during *S. sclerotiorum* infection

The transcriptional changes outlined above will be determined by the activity of TFs, many of which are themselves differentially expressed during infection. Of the DELGs, 473 were identified as TFs (Supplementary Table 3) with the largest groups being MYB, C3H, AP2-EREBP and WRKY families. Comparing the number of differentially expressed TFs to the number of predicted TF encoding genes in the lettuce genome, three families (WRKY, HSF and GATA) were significantly over-represented in DELGs (Supplementary Figure 5).

Coordinated TF activity and its timing were investigated by examining over-representation of individual TF families in the genes differentially expressed at each time point (Figure 5a). This highlighted distinct phases of transcriptional regulation during the defence response to *S. sclerotiorum*. Early regulation of multiple WRKY TFs is a key feature of the lettuce response, with over 50% of WRKY gene family members in lettuce exhibiting differential expression during the time series and the vast majority being upregulated rather than downregulated (37/41 WRKY DELGs). These differentially expressed WRKY TFs include orthologues of the Arabidopsis TFs *AtWRKY33*, *AtWRKY40,* and *AtWRKY3*, which are known positive regulators of defence pathways; *AtWRKY7*, *AtWRKY11*, *AtWRKY1*7, *AtWRKY27, AtWRKY48,* and *AtWRKY*57, which function as negative defence regulators; and a number of genes orthologous to AtWRKYs with no known defence roles (Chen et al., 2019). Birkenbihl et al. (2018) split Arabidopsis WRKY TFs into two classes – constitutively expressed and inducible. Comparing the portfolio of lettuce WRKY orthologues expressed in our dataset (Supplementary Table 7), seven (out of eight) constitutive Arabidopsis WRKYs have orthologues with constitutive expression in lettuce, and 17 (out of 19) inducible WRKYs have lettuce orthologues with differential expression in response to *S. sclerotiorum* infection, suggesting a similar division of function in lettuce. However, there are often multiple lettuce genes with orthology to a single Arabidopsis WRKY TF, and orthologues of 6 Arabidopsis WRKYs show differing expression patterns (Supp Table 7).

**Figure 5:**
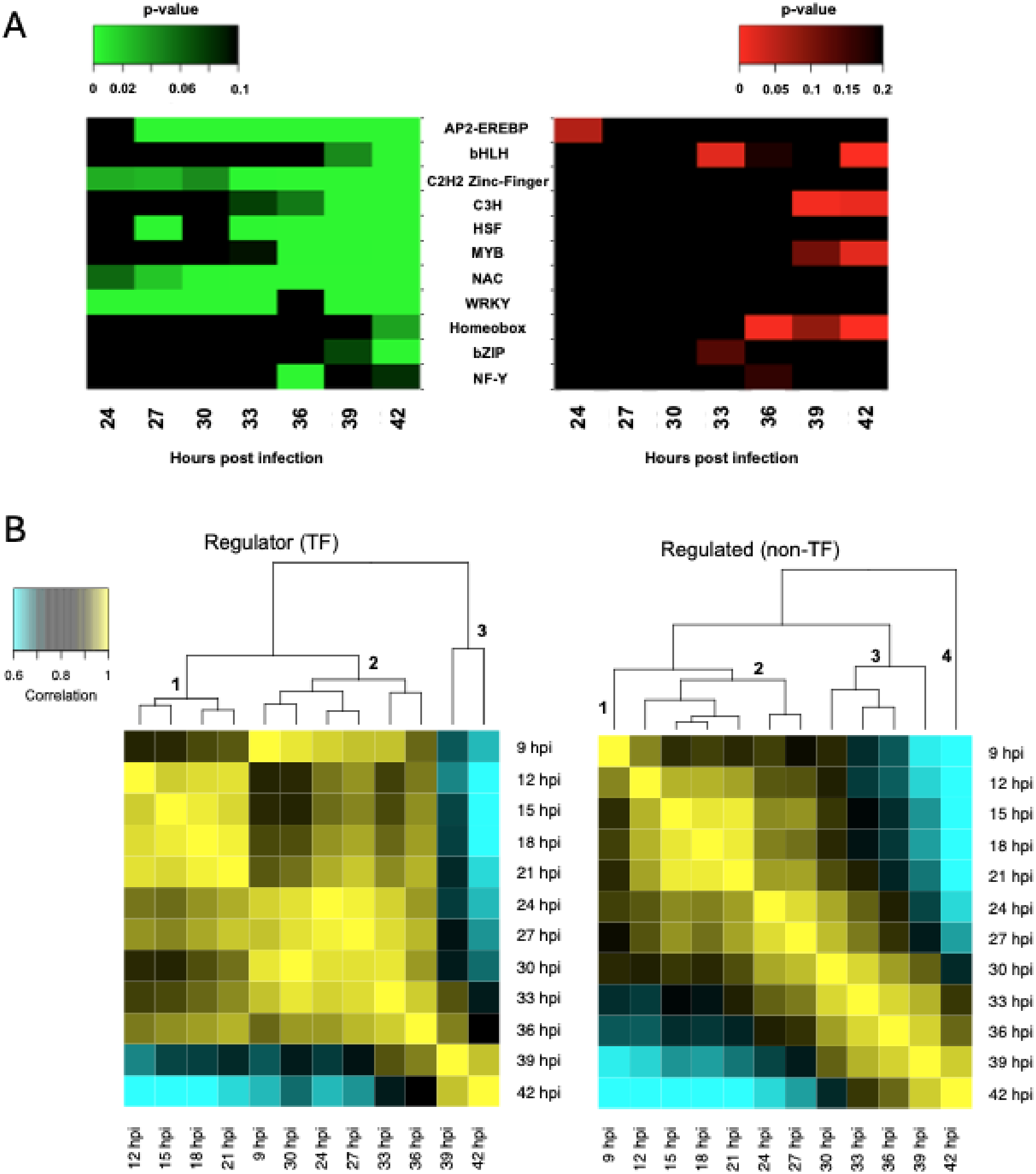
Chronology of transcriptional regulation. A) Significant over-representation of transcription factor families in differentially expressed lettuce genes (DELGs) during *S. sclerotiorum* infection. Green indicates TF families significantly overrepresented (p<0.05) in upregulated DELGs, whereas red indicates TF families significantly overrepresented (p<0.05) in downregulated DELGs. Colour bars show Benjamini-Hochberg false discovery rate corrected p-values. B) Up-regulated DELGs were split into transcription factor (regulator) and non-transcription factor (regulated) groups. A Pearson’s correlation matrix was generated between all pairs of time points using gene infected transcription counts. Hierarchical clustering of the correlation matrices is shown, with blue indicating low correlation and yellow a high correlation. Time is shown in hours post infection (hpi) and the numbering indicates the distinct phases for both regulators and regulated genes.

A second wave of TFs first showing significant differential expression at 27 and 30 hpi involves the NAC, HSF and AP2-EREBP families. Within the group of 14 differentially expressed HSFs, orthologues of *AtHsfB1* and *AtHsfB2b* were upregulated, both of which are involved in the regulation of Arabidopsis defence genes (Kumar et al., 2009; Pick et al., 2012). The 18 NAC TF genes that are upregulated in response to *S. sclerotiorum* infection include an orthologue of Arabidopsis ATAF1, a negative regulator of plant defence against *B. cinerea* (Wang et al., 2009). Within the AP2-EREBP TF family members of the ERF subfamily often impart tolerance to biotic stresses. Thirty DELGs belong to this specific subfamily, including orthologues of *AtERF1*, *AtERF15* and *AtERF9*, which impact resistance to *B. cinerea* in Arabidopsis (Berrocal-Lobo et al., 2002; Maruyama et al., 2013; Zhang et al., 2015).

Downregulated genes were only enriched for a small number of TF families and only at late time points during infection (Figure 5a). Furthermore, bHLH, C3H and MYB TFs were TF families significantly enriched in both up- and down-regulated genes, perhaps reflecting the broad biological roles of these families not only in defence but also in functions such as development, cell differentiation and phenylpropanoid metabolism (Wu et al., 2022).

We looked for evidence of these phases of TF activity by investigating the promoters of genes differentially expressed at different time points. Transcriptional reprogramming occurs via a network of TF interactions, with individual gene expression profiles likely the result of combinatorial regulation by multiple TF, hence, we looked for pairs of TF binding motifs that were enriched in the promoters of DELGs first differentially expressed at each time point (24 to 42 hpi) using the Paired Motif Enrichment Tool (Rich-Griffin et al., 2020) (Supplementary Table 8a). 568 combinations of TF motifs were found to be significantly enriched across 5 time points (24, 27, 30, 33 and 39 hpi). Only 18 of these motif pairs did not include a WRKY binding motif (W-box), and W-boxes were found enriched in combination with binding motifs for a number of other TF families including AHL, bHLH, MYB/Sant and NAC. Because we are using Arabidopsis motifs with lettuce gene promoters, the paired motif data was consolidated within TF families as differences between individual WRKY motifs, for example, are unlikely to be meaningful in lettuce (Supp Table 8b). Functional analysis of these consolidated groups was carried out by testing for GO term enrichment (Supp Table 9).

At 24 hpi, when WRKY and NAC family TFs are overrepresented in DELGs (Figure 5), the co-occurrence of both these binding sites is significantly enriched in the promoters of genes first differentially expressed at this time point. 85 gene promoters (all but one upregulated) contain both of these motifs, including five genes encoding enzymes of lettuce sesquiterpene lactone (STL) synthesis and an additional six cytochrome P450 enzymes which could be functioning in STL synthesis downstream of the known pathway to costunolide (Ikezawa et al., 2011; Nguyen et al., 2010). Nine of these 11 genes had promoters also enriched for pairs of WRKY motifs, with promoters from an additional gene encoding a known STL biosynthesis enzyme (GAO3) and one further cytochrome P450 enzyme enriched for pairs of WRKY binding motifs (but no NAC). The GO term “drug transmembrane transport” was enriched in the genes with pairs of WRKY motifs (Supp Table 9), and four genes encoding proteins in the ABC transporter family were in this group. Given that all these genes were upregulated in response to infection, the production and secretion of STLs appears to be an early response to the pathogen controlled by combinations of WRKY and NAC TFs.

At 27 hpi NAC and AP2/EREBP TFs are overrepresented in differentially expressed genes (Fig 5A), and binding motifs for both these families are enriched in combination with WRKY binding motifs in promoters of genes first differentially expressed at this time point (Supp Table 9). The respiratory burst is a biological process enriched in genes with WRKY and NAC motifs, along with protein ubiquitination with three U-box E3 ubiquitin ligase gene promoters containing pairs of WRKYs and NAC motifs. Six heat shock related gene promoters also contain pairs of WRKY motifs, including two heat shock factors, suggesting that WRKYs may partly drive the enrichment of heat shock response at this time point (Fig 5A), fitting with combinatorial regulation of thermotolerance by WRKY TFs in Arabidopsis (Li et al., 2011).

GO terms relating to the JA response are enriched amongst genes first differentially expressed at 33 hpi. Four genes involved in the synthesis/action of JA contain pairs of WRKY motifs in their promoters: lipoxygenase, allene oxide cyclase, a TIFY domain containing protein and 12-oxophytodienoate reductase 2 (*OPR2*). The first three are upregulated, with *OPR2* being downregulated. This fits with the finding in maize that OPR2 acts to negatively regulate JA biosynthesis during pathogen infection (Huang et al., 2023) and suggests a key function for combinatorial WRKY activity.

Genes first differentially regulated at 39 hpi, show a very different TF motif enrichment profile to earlier time points. At 39 hpi, promotors were enriched for motifs bound by bHLH, bZIP and ATHB TFs matching the shift in TFs expressed from this time point (Figure 5A).

### Timing of the infection strategy of *S. sclerotiorum*

Previous work from time series transcriptome profiling in Arabidopsis during JA treatment indicated distinct phases of transcriptional dynamics, with groups of genes becoming expressed in discrete blocks over time (Hickman et al., 2017). These large-scale changes in transcriptome are termed “transcriptional switches”. Using the temporal resolution of our infection time series data, a pair wise correlation matrix was generated comparing each time point to each other, using the infected mean count values of samples. Correlation values were clustered using unsupervised hierarchical clustering, indicating which samples show closely related expression patterns. We performed this separately on up and down-regulated DELG TFs and non-TFs. No clear switches of TF activity were evident in downregulated DELGs (Supplementary Figure 6) but it was possible to delineate three distinct phases of activity for up-regulated TFs: 12-21 hpi, 24-36 hpi and 39-42 hpi (Figure 5b). Regulated genes (i.e. the targets of TFs) behaved in four less distinct temporal phases: 12-21 hpi, 24 to 27 hpi, 33 to 39 hpi and 42 hpi (Figure 5b). The increased number of phases in regulated genes may reflect differences in the time between the change in regulation of a gene and accumulation of mRNA (Figure 2c).

To determine whether changes in pathogen gene expression (infection strategy) correlated to transitions in regulation of the lettuce defence response, pathogen reads were grouped into discrete early (12-21 hpi), middle (24-36 hpi) and late (39 and 42 hpi) stages corresponding to the DELG transcriptional switch phases. 71 differentially expressed *S. sclerotiorum* genes (DESGs) were identified between early and middle stages (E-M) including a single TF with no known function, and 2760 DESGs were differentially expressed between the middle and late (M-L) stage of infection. Hence the majority of significant changes in pathogen gene expression occurred after 36 hpi (Supplementary Table 4). Only 51 genes were differentially expressed between both E-M and M-L time points. The number of *S. sclerotiorum* reads was low at early time points, so there may not be enough sensitivity in the data to detect all crucial early changes in pathogen transcriptome.

Core biological processes involved in translation, transcription, carbohydrate metabolism, protein synthesis and modification were over-represented in DESGs (Supplementary Table 10a). To explore the infection strategies of the pathogen in more depth, DESGs were categorised based on functional annotations obtained from Amselem et al. (2011), Derbyshire et al. (2017), Heard et al. (2015), the CAZyme database (www.cazy.org taxonomy ID 665079), the presence of conserved Pfam domains and BLAST identities and their predicted roles in pathogenicity (Table 1). We observed expression of known and potentially novel pathogenicity factors.

**Table 1:** *S. sclerotiorum* genes differentially expressed during lettuce infection with potential virulence functions. Early, 12 to 21 hours post infection; Middle, 24 to 36 hours post infection and Late, 39 and 42 hours post infection.

|  |  | **# of differentially expressed *S. sclerotiorum* genes** |  |
|  |  | **Between Early and Middle** | **Between Middle and Late** |
|---|---|---|---|
| **Overall number of genes** |  | 71 | 2760 |
| **Secretome** | Total | 11 | 170 |
|  | Effector candidates | 3 | 29 |
| **CAZymes** | Total | 6 | 110 |
|  | Glycoside hydrolase | 5 | 61 |
|  | Glycosyltransferase | 1 | 19 |
|  | Carbohydrate esterase | 0 | 10 |
|  | Polysaccharide lyase | 0 | 2 |
|  | Auxiliary activity | 0 | 10 |
| **Appressorium formation** |  | 0 | 4 |
| **Secondary metabolism** |  | 4 | 18 |
| **Apoptosis** |  | 0 | 7 |
| **Transcription factors** |  | 1 | 53 |

The expression of a large number of CAZymes, in particular glycosyl hydrolases (GHs) and carbohydrate esterases (CEs), supports the findings of other studies examining *Sclerotinia* species on other hosts, highlighting their potential importance in pathogenicity (Lyu et al., 2015; Orshinsky et al., 2012; Seifbarghi et al., 2017). Of the M-L differentially expressed CAZymes 13% strictly use pectin as a substrate, approximately half of the potential pectin CAZyme arsenal of *S. sclerotiorum* (Supplementary Table 10b). As pectin is a major component of the plant cell wall, the secretion of these pectin-related CAZymes likely contributes to the degradation of the plant cell wall during colonisation. The GH28 subfamily of polygalacturonases (PGs), which are involved in pectin degradation and tissue maceration, are believed to be key in *S. sclerotiorum* infection (Amselem et al., 2011). 94% (16/17) of identified GH28 PGs exhibited M-L differential expression during the time series. The neutral endo-PGs *SsPg1* (*sscle_16g108170*), *SsPg3* (*sscle*_*09g070580*), *SsPg5* (*sscle*_*02g018820*) and *SsPg6* (*sscle*_*12g088720*) and exo-PGs *Ssxpg1* (*sscle*_*04g035440*) and *Ssxpg2* (*sscle*_*02g018610*) have been well characterised as being transcriptionally regulated during *S. sclerotiorum* pathogenesis (Li et al., 2004). SsPg1 is believed to play a role in initial colonisation and lesion expansion whereas the roles of the other PGs remain uncharacterised. In the lettuce-*S. sclerotiorum* pathosystem only *SsPg1*, *SsPg3* and *SsPg6* were found to be differentially expressed, identified between middle and late stages of infection (Figure 6). Comparison of the expression of these endo-PGs to those regulated during *S. sclerotiorum* infection of carrot (Kasza et al., 2004), *B. napus* (Seifbarghi et al., 2017) and *Phaseolus vulgaris* (bean) (Oliveira et al., 2015), reveals no consistent expression or order of regulation between pathosystems. For instance, *SsPg6* was expressed during lettuce, carrot, and bean challenge, but not expressed in *B. napus*, whereas *SsPg5* was only expressed during infection of carrot.

**Figure 6:**
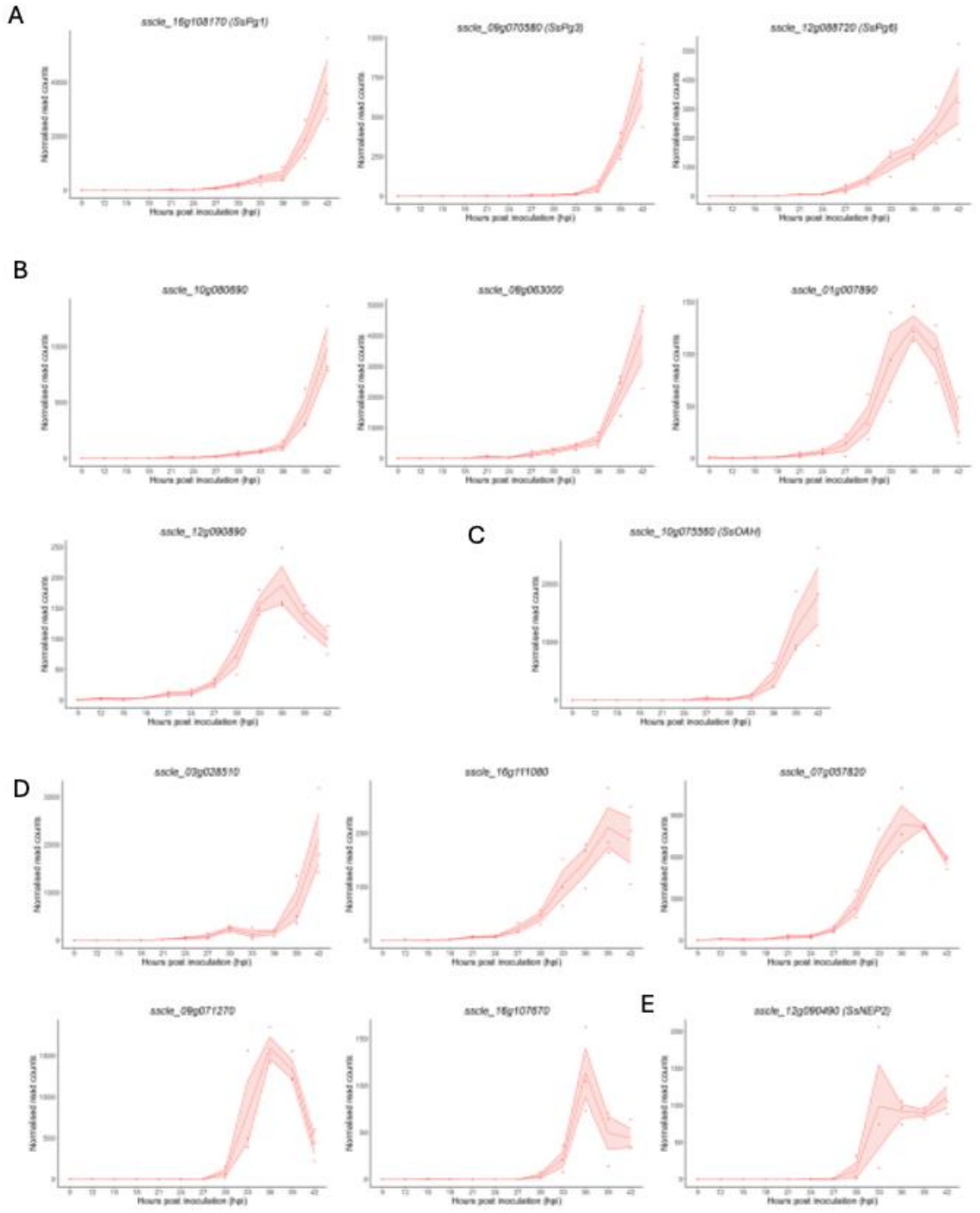
Expression profiles of selected *S. sclerotiorum* genes. A) Endopolygalacturonase encoding genes *SsPg1* (*sscle_16g108170*), *SsPg3* (*sscle*_*09g070580*) and *SsPg6* (*sscle*_*12g088720*). B) Cellulase genes *sscle 10g080690*, *sscle 08g063000*, *sscle 01g007890* and *sscle 12g090890* demonstrating differences in expression profile during infection of lettuce leaves. C) oxaloacetate acetyl hydrolase gene, *sscle 10g075560*. D) Known (*sscle_03g028510*) and putative (*sscle_16g111080, sscle_07g057820, sscle_09g071270, sscle_16g107670*) effectors. E) *SsNEP2* (*sscle_12g090490).* Mean read count after size factor normalisation is shown ±standard error (n=3).

Numerous genes encoding proteins involved in cellulose and hemi-cellulose degradation were identified as up-regulated DESGs. Three M-L differentially expressed cellulases (*sscle_10g080690*, *sscle_08g063000* and *sscle_03g026960*) were up-regulated from 30 hpi until the end of the time series, whereas others (*sscle_01g007890*, *sscle_05g047370* and *sscle_12g090890*) exhibited a sudden increase in expression at 30 hpi, peaking at 36 hpi before decreasing rapidly in expression by 42 hpi (Figure 6). The transient expression of these CAZymes suggests their involvement at a specific stage of the infection process and emphasises the value of the high-resolution time series approach for capturing such gene expression changes. Glycosyltransferases (GTs) have been detected in a range of fungal species, with certain CAZyme families exhibiting species specificity (Zhao et al., 2014). Their role in pathogenicity is not clear, but the *S. sclerotiorum* gene, *SsBGT1*, was induced in response to the phytoalexin brassinin and during infection of *B. napus* and the purified recombinant enzyme could glucosylate brassinin (Sexton et al., 2009). Our time series shows differential regulation of 19 GTs belonging to a range of families including GT1, GT2 and GT20, with the majority upregulated, peaking between 33 and 39 hpi.

The production of oxalic acid is key for the virulence of *S. sclerotiorum* (Cessna et al., 2000; Williams et al., 2011). This is synthesised from oxaloacetate via oxaloacetate acetyl hydrolase (OAH), shown to be required for oxalic acid production and full lesion development in *S. sclerotiorum* (Liang et al., 2015). The *OAH* gene (*sscle_10g075560*) was identified as a M-L DESG exhibiting up-regulation from 33 hpi (Figure 6). Production of oxalic acid is impacted by the pH responsive zinc-finger domain transcription factor pac1 (Rollins, 2003), but *pac1* (*sscle_06g049830*) was not differentially expressed during our time series. In *B. napus* during *S. sclerotiorum* infection *pac1* is only differentially expressed at 48 hpi (Seifbarghi et al., 2017), however, the *Aspergillus nidulans* orthologue is activated by cleavage of the full-length protein, and truncating *S. sclerotiorum* pac1 constitutively activates it (Kim et al., 2007), suggesting post-translational regulation.

Putative effectors in *S. sclerotiorum* have been predicted by Guyon et al. (2014) and Derbyshire et al. (2017), however both studies identified significantly different effector complements with only six effectors predicted in both studies. Of the total 139 effector candidates predicted from the two studies, 29 were DESGs in this study, most of which were identified by the Guyon et al. (2014) prediction pipeline (Supplementary Table 10c). All 29 were M-L DESGs with 3 (*sscle_07g057820, sscle_09g071270, sscle_16g107670*) also being differentially expressed between the early and middle stages of infection (E-M DESGs) (Figure 6). The lack of differential expression of an effector during infection does not necessarily mean that it is not playing a role in virulence, as expression could be constitutive, however increased transcript level does support activity. The effector SsSSVP1 (*sscle_01g003850*) plays an important role in virulence during Arabidopsis infection (Lyu et al., 2016), however its transcript abundance was not significantly differentially regulated during infection of lettuce, neither was the putative effector SsITL (*sscle_08g068500*)(Tang et al., 2020). RNA-Seq analysis during infection of *B. napus* found *sscle_16g111080* was expressed throughout infection (Seifbarghi et al., 2017). We observed increased expression from 15 hpi falling after 39 hpi (Figure 6). The Ssv263 protein (*sscle_03g028510*), unique to *S. sclerotiorum* and *B. cinerea*, was proposed as an effector candidate as *ssv263* mutants showed reduced virulence during *B. napus* infection (Liang et al., 2013) and its strong induction of expression in our data support this (Fig. 6). Of the two secreted necrosis and ethylene-inducing peptides *SsNEP1* (*sscle_04g039420*) and *SsNEP2* (*sscle_12g090490*), only *SsNEP2* was differentially expressed during lettuce challenge (Fig. 6). Levels of *SsNEP1* were much lower than those of *SsNEP2* during infection of *B. napus* leaves (Bashi et al., 2010) suggesting *SsNEP2* may play a larger role in virulence. Indeed, a mutant of *S. sclerotiorum* with SsNEP2 deleted, has reduced virulence on both Arabidopsis and *N. benthamiana* (Yang et al., 2022). Our identification of DESGs during lettuce infection therefore highlights known and candidate effectors that may a role in pathogenicity on this host.

## Discussion

Disease outcome is determined by a combination of pathogen virulence and host defence. Simultaneous changes in pathogen and host gene expression suggest a correlation between the biological processes they encode, warranting further investigation. High-density time series RNA sequencing enables defined delineation of gene expression levels over time, in a manner not achievable with single/few time point experiments. This study successfully captures both host and pathogen transcriptomic data for lettuce and *S. sclerotiorum* from detached leaf infection assays over 42 hpi, with three-hour resolution. It highlights the use of a dual RNA-seq time series for analysis of plant-pathogen interactions, along with the technical caveats of low RNA content for the pathogen at early time points. Elucidating the defence mechanisms of lettuce during challenge with *S. sclerotiorum* will potentially help to identify sources of lettuce resistance for breeding, whilst the corresponding pathogen data can provide an insight into the strategies used by *S. sclerotiorum* to evade host defence and establish infection.

This high-resolution time series has highlighted discrete phases of host and pathogen gene expression changes, and that substantial transcriptional reprogramming occurs in the host before lesion expansion. Strategies to enhance endogenous disease resistance should focus on these early stages and time series data are extremely valuable in inferring causal gene regulatory networks underlying control of the defence response. As expected WRKY TFs likely play a key role in regulating the lettuce defence response but our paired motif analysis refines this to enable combinatorial predictions of TF action, for example, WRKY plus NAC TF motifs are enriched in the promoters of sesquiterpene lactone biosynthetic genes. In the pathogen, key virulence enzymes are upregulated during infection, with evidence of the pathogen tailoring its attack strategy to specific hosts. Together this data set drives our understanding of the regulation of defence and virulence during *S. sclerotiorum infection* of lettuce.

17% of the lettuce genome was differentially expressed in response to *S. sclerotiorum* infection during our time series. Wu et al. (2016) identified changes in 20% of the *B. napus* genome during *S. sclerotiorum* infection, whilst Seifbarghi et al. (2017) found that in the same pathosystem 8.8% of the genome was up-regulated by 48 hpi. The degree of transcriptomic changes observed in our study suggests that lettuce initiates a similar level of remodelling during *S. sclerotiorum* attack as other plant species. In order to examine the temporal aspect of the host-resistance mechanisms the timings of the 6446 DELGs were explored in greater detail by examining their times of perturbation and TOFDEs. The majority of changes in gene expression did not occur until 24 hpi. This is later than observed in the Arabidopsis-*B. cinerea* pathosystem (Windram et al., 2012), suggesting that *S. sclerotiorum* has a slower infection process than *B. cinerea*.

At the early stages of infection, the host relies upon its ability to detect the pathogen and rapidly activate defence strategies to evade destruction. It would be expected that RLKs would be expressed at the early stages of infection, detecting PAMPs such as chitin. This study observed significant up-regulation of LRR, LySM and WAK domain RLKs from 24 hpi and down-regulation from 36 hpi. The high number of differentially expressed potential pathogen recognition receptors is not unexpected; for example, during *S. sclerotiorum* infection of *Brassica napus* numerous LRR-RLKs and WAKs responded to infection (Wu et al., 2016), and reflects the networks of functional interactions between and within these different groups of proteins (Wu et al., 2018).

ETI induced resistance is not commonly linked to resistance against necrotrophic fungal pathogens. Only the TIR-NB-LRR class of R-protein encoded by *RLM3* has been shown to provide gene-for-gene resistance to the necrotrophic fungi *B. cinerea*, *Alternaria brassicae* and *A. brassicicola* in Arabidopsis (Staal et al., 2008). To date, no R-genes have been associated with *S. sclerotiorum* resistance, although we observed differential regulation of 61 of the NB-LRR lettuce genes identified by Christopoulou et al. (2015). These were differentially expressed from 9 hpi with TOFDEs of between 24 hpi and 42 hpi. The majority (55%) of up-regulated NB-LRRs were significantly differentially expressed at 30 and 33 hpi, whereas all of those down-regulated were significantly differentially expressed at 39 and 42 hpi. An increasing number of studies have shown induction of NB-LRR gene expression in response to pathogens and other stresses (Sutherland et al., 2025). Our results found that a large number of lettuce NB-LRRs show increased mRNA levels as a result of *S. sclerotiorum* attack. The timing of potential *S. sclerotiorum* effector expression with lettuce NB-LRR expression suggests that effector detection may be underlying these changes in expression. Together with the number of DESG effectors and indications that *S. sclerotiorum* may possess a biotrophic phase, a role for ETI (albeit not strong enough to prevent pathogen ingress) in lettuce-*S. sclerotiorum* interactions is conceivable.

A multitude of lettuce transcription factors potentially involved in the defence response against *S. sclerotiorum* were identified during this time series. Members of the WRKY TF family were particularly prevalent, being significantly over-represented among differentially expressed TFs. These include WRKYs whose Arabidopsis orthologues have known roles in defence (e.g. *WRKY33* and *WRKY15*)(Birkenbihl et al., 2018), as well as WRKYs without previously elucidated roles in defence. Furthermore, their prominence in the defence response was highlighted by the significant over-representation of the W-box in DELGs individually and as dual-motifs. WRKYs have extensively been linked to biotic stress responses across a range of plant species. Their induction is observed in transcriptomic studies on *B. napus* and *Brassica rapa* during *S. sclerotiorum* infection (Joshi et al., 2016; Wu et al., 2016) and Arabidopsis during *B. cinerea* challenge (Windram et al., 2012). The significantly enriched dual-motifs identified in this study point towards a complex web of transcriptional regulation potentially involving self-regulation and complexes of TFs.

A key output of this study was the annotation of putative groups of PR family genes in the lettuce genome including: *β*-1,3-glucanases (PR-2), chitinases (PR-3,4 and 11), proteinase inhibitors (PR-6), peroxidases (PR-9), defensins (PR-12), thionins (PR-13), lipid transfer proteins (PR-14), as well as polygalacturonase-inhibiting proteins and other groups of small cysteine rich peptides. Changes in chitinase and peroxidase expression occurred early within the infection process from 12 and 9 hpi respectively, with differential expression from 24 hours onwards, whereas protease inhibitor activity arose later from 27 hpi. This is of interest as it elucidates early responses which could be manipulated for resistance. Intriguingly, only one defensin was identified within DELGs, despite their function as antifungal proteins. Multiple *S. sclerotiorum* proteases were differentially expressed from 24 hpi. Proteinase inhibitor activity in lettuce was observed from 27 hpi suggesting that lettuce detects and responds rapidly to the presence of *S. sclerotiorum* proteases.

Successful fungal infection is dependent upon the ability of the pathogen to penetrate the plant cell cuticle and colonise. In fungal species this is aided by the secretion of cell wall degrading enzymes, oxalic acid and effectors, as well as manipulation of ROS (Rodriguez-Moreno et al., 2018). During this infection experiment *S. sclerotiorum* was able to successfully colonise lettuce, overcoming its defence mechanisms, as is evidenced by the visual identification of lesions at 42 hpi. During *S. sclerotiorum* challenge of lettuce, glycoside hydrolases and carbohydrate esterases were the primary CAZymes differentially regulated, mainly involved in pectin degradation. Our analysis revealed several glycosyltransferases potentially involved in the infection process, a class of CAZymes whose role in fungal necrotroph pathogenicity has not been fully explored. However a study of a conserved glycosyltransferase in *Zymoseptoria tritici* proposes a role of glycosyltransferases in hyphal growth (King et al., 2017). Many effectors have been predicted in *S. sclerotiorum*, 23% of which exhibited significant changes in expression during infection of lettuce making them ideal candidates for additional investigation. The effectors SSITL and SsSSVP1, which were not differentially regulated during this study, play significant roles in facilitating colonization in other hosts (Lyu et al., 2016; Tang et al., 2020). Lack of their detection as DESGs within this pathosystem is likely a result of divergent host and *S. sclerotiorum* isolate pathogenicity mechanisms, or due to constitutive expression/post-translational regulation. The beginning of necrotic lesions was visible at 42 hpi, indicating that initial penetration had occurred with subsequent initiation of cell death. Differential up-regulation of *SsPg1*, *SsPg3*, *SsPg6* and *SsNEP2* which encode proteins involved in tissue maceration was observed prior to necrosis supporting their role in lettuce infection. Analysis of *S. sclerotiorum* gene expression when infecting six different host plants identified 52% of the upregulated genes (compared to plate-grown mycelia) as specific to one host (Kusch et al., 2021). Differences in the use of pathogenicity factors between hosts highlights the fine-tuned attack strategy used by *S. sclerotiorum.* It also indicates the value of examining high-resolution transcriptomic data to confirm candidates prior to direct experimental testing.

## Methods

### Plant growth conditions and infection

*Lactuca sativa* cv. Saladin plants were grown in a glasshouse at 20°C. The third true leaf was taken from four-week-old plants and placed onto 0.8% tap water agar in 35 x 23 cm propagator trays (12 leaves per tray, 500 mL agar per tray). Leaves were inoculated by pipetting four 10 µL drops of an ascospore suspension (1 x 10^5^ spores/mL 50% potato dextrose broth (PDB)) of the highly aggressive *Sclerotinia sclerotiorum* isolate P7 (Taylor et al., 2014) onto the adaxial side of each leaf using the method described by Taylor et al. (2017). Control samples were inoculated with 10 µL of 50% PDB only. Trays were sealed and incubated in a controlled environment chamber at 20°C, 12 h light, 12 h dark. Every 3 h after inoculation, from 9 h to 42 h inclusive, leaf disc samples were taken from around the droplet sites of mock and infected leaves using a 16.25 mm diameter cork borer. Each sample, consisting of all four discs from an individual leaf, was flash-frozen in liquid nitrogen and stored at −80°C. Three leaves were sampled at each time point for three biological replicates. A randomised sampling strategy was devised using the randomize function of Genstat version 12 (VSN International), ensuring that one leaf from each replicate tray (at a random position) was sampled at each time point.

### RNA sequencing and data processing

RNA was extracted using TRIzol (Thermo Fisher Scientific), following the manufacturer’s guidelines but using 1 mL of TRIzol, followed by clean-up with a QIAGEN RNeasy Kit. Any remaining DNA was removed using DNase I (Sigma), following the manufacturer’s guidelines. Libraries were prepared using the Illumina TruSeq RNA V2 kit. Samples were sequenced using a HiSeq 2500, using 100 bp paired-end reads. The sequencing files are available at SRA under project ID PRJNA1015113.

### Quality control, alignment and transcript quantification

Following quality assessment using FASTQC (https://www.bioinformatics.babraham.ac.uk/projects/fastqc/), technical sequencing replicates were concatenated using the bash cat command. Paired-end reads were aligned to a joint *L. sativa* and *S. sclerotiorum* genome, created by concatenation of the *L. sativ*a genome (Reyes-Chin-Wo et al., 2017) and *S. sclerotiorum* genome (Derbyshire et al., 2017). Alignment of reads to the reference genome was carried out using STAR (Dobin and Gingeras, 2015) with the manual stated ENCODE parameters except for -\--alignIntronMax 50000, -\--alignMatesGapMax 10000. Reads were quantified using the RSEM (Li and Dewey, 2011) rsem-calculate-expression function with the following parameters -\--paired-end, -\--bam, -\--nobamoutput and -\--forward-prob 0.5.

Genes coding for ribosomal RNA were removed from the analysis, along with two control sample replicates containing substantial amounts of *S. sclerotiorum* reads; one at 36 h post infection and the other at 39 h post infection. Library normalisation of lettuce reads was performed using size factors calculated in DESeq2 (Love et al., 2014) using all reads. Principal component analysis was carried out using prcomp function in R version 3.3.1 upon DEseq2 size factored and variance-stabilised transformed (vst) lettuce count data. Genes with zero reads over the entire time series were removed prior to identification of differentially expressed genes.

### Identification of differential gene expression

Differentially expressed lettuce genes (DELGs) were identified between mock-inoculated and pathogen-inoculated samples in R version 3.3.1 using the limma package (Ritchie et al., 2015) linear model fitting and empirical Bayes inference, with count data transformed to normal scale using log-cpm as per the voom method (Law et al., 2014), as well as the maSigPro package (Nueda et al., 2014).

Count data for voom transformation was filtered to contain only genes with reads present in more than 6 individual samples across the time series prior to inputting. With limma DELGs were calculated for each time point and over the course of the time series using the decideTests function and filtering on a statistical significance value of p ≤ 0.01. DESeq2 size factored count data was used for maSigPro, filtered on genes containing >100 total reads. Default parameters for RNA-Seq count data were used and a statistical significance value of p ≤ 0.01 was used. Adjustment for multiple testing in both programs was carried out using Benjamini and Hochberg correction (Benjamini and Hochberg, 1995) and the outputs of both programs were combined to produce a final list of DELGs.

Differentially expressed *S. sclerotiorum* genes (DESGs) were identified using DESeq2 (Love et al., 2014). Infected sample time points were divided into early (12 hpi to 21 hpi), middle (24 hpi to 36 hpi) and late (39 hpi and 42 hpi) groups. Genes with <300 reads across the time series were removed from the analysis and size factoring was carried out separately on samples 12 – 36 hpi (early to middle) and samples 24 – 48 hpi (middle to late). Genes were determined as significantly differentially expressed (p ≤ 0.01) between early and middle, or middle and late samples, with actual sample time point as a coefficient and time group ‘early’, ‘middle’ and ‘late’ as a condition.

### Direction of regulation and time of first differential expression

Direction of regulation (up- or down-regulation) of DELGs was identified by calculating the difference between the area under the curve for mock infected and infected expression profiles for each gene using R version 3.3.1. Time of first differential expression (TOFDE) was identified using limma-voom analysis of differential expression between mock and infected samples pair-wise at each time point. TOFDE was determined to be the first time point at which Benjamini and Hochberg adjusted p ≤ 0.05. DETime was used to identify time of initial perturbation between mock and infected expression profiles on vst transformed count data for DELGs (Yang et al., 2016).

### Gene descriptions and gene ontology over-representation analysis

Genes were annotated with descriptions, protein domains, gene ontology (GO) terms and Arabidopsis orthologue information from the published lettuce genome (Reyes-Chin-Wo et al., 2017). Due to the lack of lettuce GO terms, GO slim terms for homologous Arabidopsis genes downloaded from the TAIR database (www.arabidopsis.org) were combined with lettuce GO terms for analyses.

Transcription factors were identified and grouped into families based upon their Pfam protein domains corresponding to those of known plant transcription factor families. Small cysteine-rich peptides (CRPs) were identified in lettuce using hmmscan from the HMMER package (version 3.1b2) (http://hmmer.org/). Hidden markov models for CRPs (Zhou et al., 2013) were scanned against the published lettuce gene protein sequences with an E-value threshold of 0.001. Leucine-rich repeat (LRR) receptors were identified using annotations generated by (Christopoulou et al., 2015). Genes containing domains characteristic of lysin-motif (LysM)-containing receptor like kinases (RLKs) and wall-associated kinases (WAKs) were identified using hmmscan using the HMMs PF00069.24 for protein kinase, PF01476.19 for LysM domain and PF08488.10 for WAK domain (http://pfam.xfam.org/). Proteinase inhibitors were identified using the tomato wound-induced proteinase inhibitor 1 protein sequence (Sels et al., 2008) as a template for BLASTP and confirmed by the presence of the Pfam domain PF00280.

Over-representation of gene groups was established using ‘phyper’ hypergeometric testing in R 3.3.1. Transcription factor family over-representation for DELGs at each time bin was calculated using the hypergeometric distribution with FDR correction. A heatmap of adjusted p-values was then generated using the gplots:heatmap.2 function in R. Testing for GO term enrichment was carried out using the topGO R package (Alexa and Rahnenfuhrer, 2023) using a Fishers statistical test (p ≤ 0.05).

*S. sclerotiorum* genes were annotated using Interproscan and published biological activities (Amselem et al., 2011). CAZymes were identified using the CAZY database (http://www.cazy.org/) (Cantarel et al., 2009).

### Paired motif enrichment analysis

Promoter regions 500 bp upstream of predicted gene transcription start sites were extracted from the lettuce genome (Reyes-Chin-Wo *et al*. 2017). Transcription factor binding site probability matrices were downloaded from the JASPAR database (https://jaspar.elixir.no/) producing a motif database of 227 TFs. FIMO (Grant et al., 2011) was used to identify and score motif hits within each promoter sequence. Paired motif enrichment analysis was carried out using the methodology of Rich-Griffin et al. (2020). For each motif-promoter pair we determined the number of motif hits to consider and assigned a score by taking the geometric mean *p* of the top *k* FIMO probability scores for non-overlapping hits and computing the binomial probability of observing at least k hits of probability p in a 500 bp promoter. The value of *k* that minimised the binomial probability was taken to indicate the most likely number of binding sites and the *k* hits were recorded for subsequent analysis if 1 ≤ *k* ≤ 5. For paired motif enrichment analysis, the 6000 lowest-scoring promoters for each motif, ordered by increasing binomial probability, were classified as promoter-hits for that motif. The binomial probability of the 6000-th promoter for each motif was retained as a motif-specific probability threshold. For every possible pair of motifs we identified the promoters containing both motifs. Within these promoters, any overlaps between recorded motif hits were characterised. For each overlap, we calculated the information content (IC) based on the probability matrices of the motifs and if the IC of the overlap for either motif exceeded 4 (indicating highly conserved bases are within the overlap), then these hits were excluded. The binomial probability was re-calculated for the remaining hits and if this score was below the recorded motif-specific probability threshold, then the two motifs were considered as co-localised in the promoter. DELGs split into their TOFDE groupings were tested for enrichment of pairs of motifs using hypergeometric testing with Bonferroni p-value correction performed for each gene set separately. A p-value of ≤0.05 was used to establish significance.

### Transcription factor switch points

This analysis was performed as described in Hickman et al. (2017). The analysis was performed on size factored count data grouped into upregulated DELG TFs, downregulated DELG TFs, upregulated DELG non-TFs and downregulated DELG non-TFs. A Pearson correlation matrix for each group of genes was made by comparing expression values for all pairs of time points. Correlation matrices were clustered using Euclidean distance with average linkage. Visualisation of correlation matrices using dendrograms was used to examine phases of gene expression.

## Author contributions

The study was conceived and designed by KD and JC. Experimental work was carried out by ATay and AJ and data analysis by ER, RH, ATal, HP and CRG with input from SO, JC and KD. The manuscript was written by ER and KD, with input from HP and MP. All authors reviewed and edited the manuscript.

## Acknowledgements

The work was supported by the Defra funded Vegetable Genetic Improvement Project (VEGIN) and a Biotechnology and Biological Sciences Research Council (BBSRC) grant to KD and JC (BB/M017877/1 and BB/M017877/2). ER was funded by a University of Warwick Chancellor’s Scholarship. MP and HP were funded by the BBSRC White Rose Doctoral Training Partnership in Mechanistic Biology (BB/T007222/1), with HP co-funded by A. L. Tozer Ltd. We thank Prof. David Pink and Dr Paul Hand (University of Warwick and subsequently Harper Adams University) for their input. We thank Dr Mark Derbyshire for providing Interproscan results for *S. sclerotiorum*.

## Data Availability

All data is available either within the supporting information of this manuscript or in the NCBI Short Read archive under Bioproject PRJNA1015113 (time series data).

