## Supplementary Figures for "Temporal dynamics of transcriptome reprogramming in host and pathogen during infection of lettuce (*Lactuca sativa*) by the fungal pathogen *Sclerotinia sclerotiorum*"

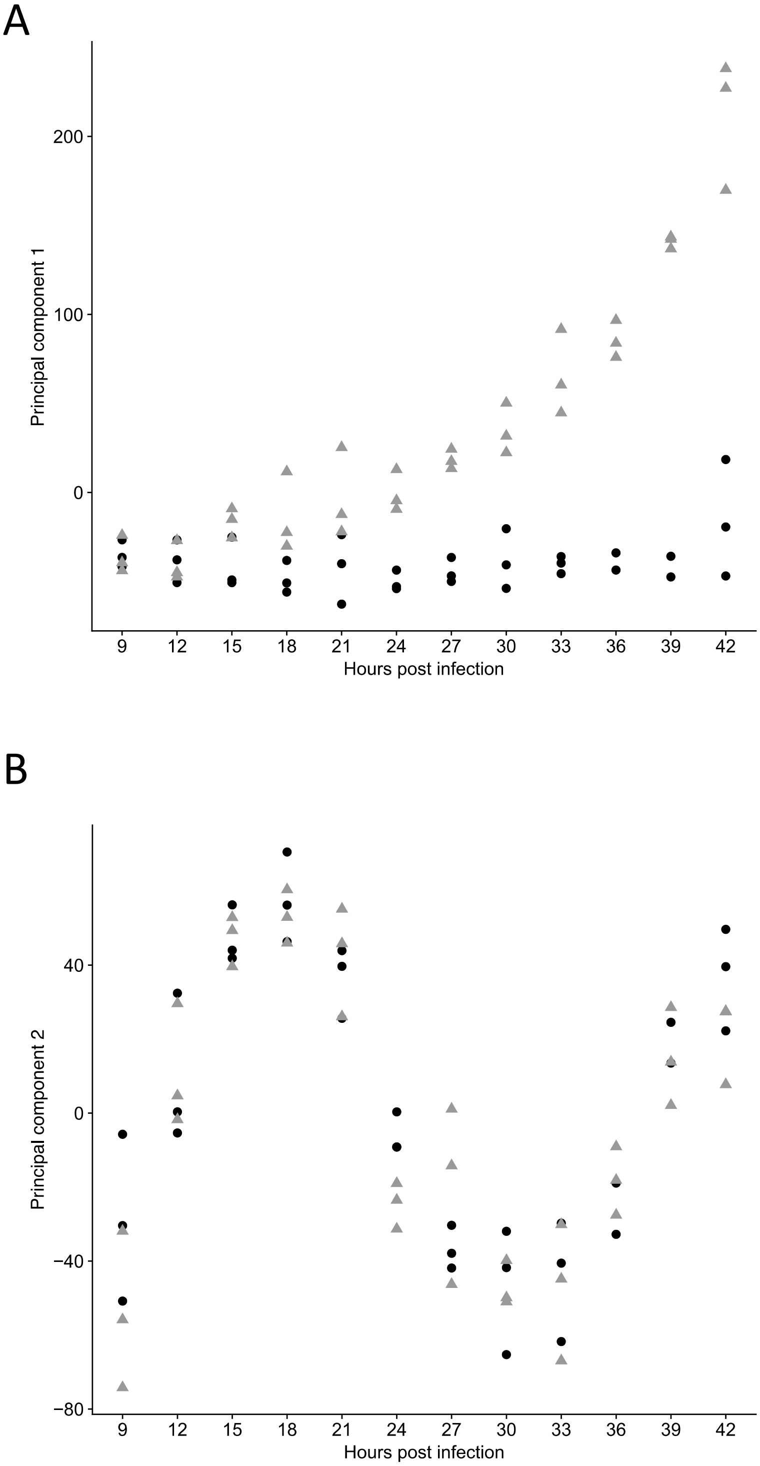


**Supplementary Figure 1: Principal component analysis of normalised lettuce reads.** Principal component analysis reveals that the primary source of variability within the dataset (A) is related to the progression of *S. sclerotiorum* infection with the second source of variation (B) due to circadian and/or diurnal rhythms. The proportion of variance explained by the first and second principal components is 40% and 13% respectively. Black circles denote mock samples and grey triangles denote infected samples.

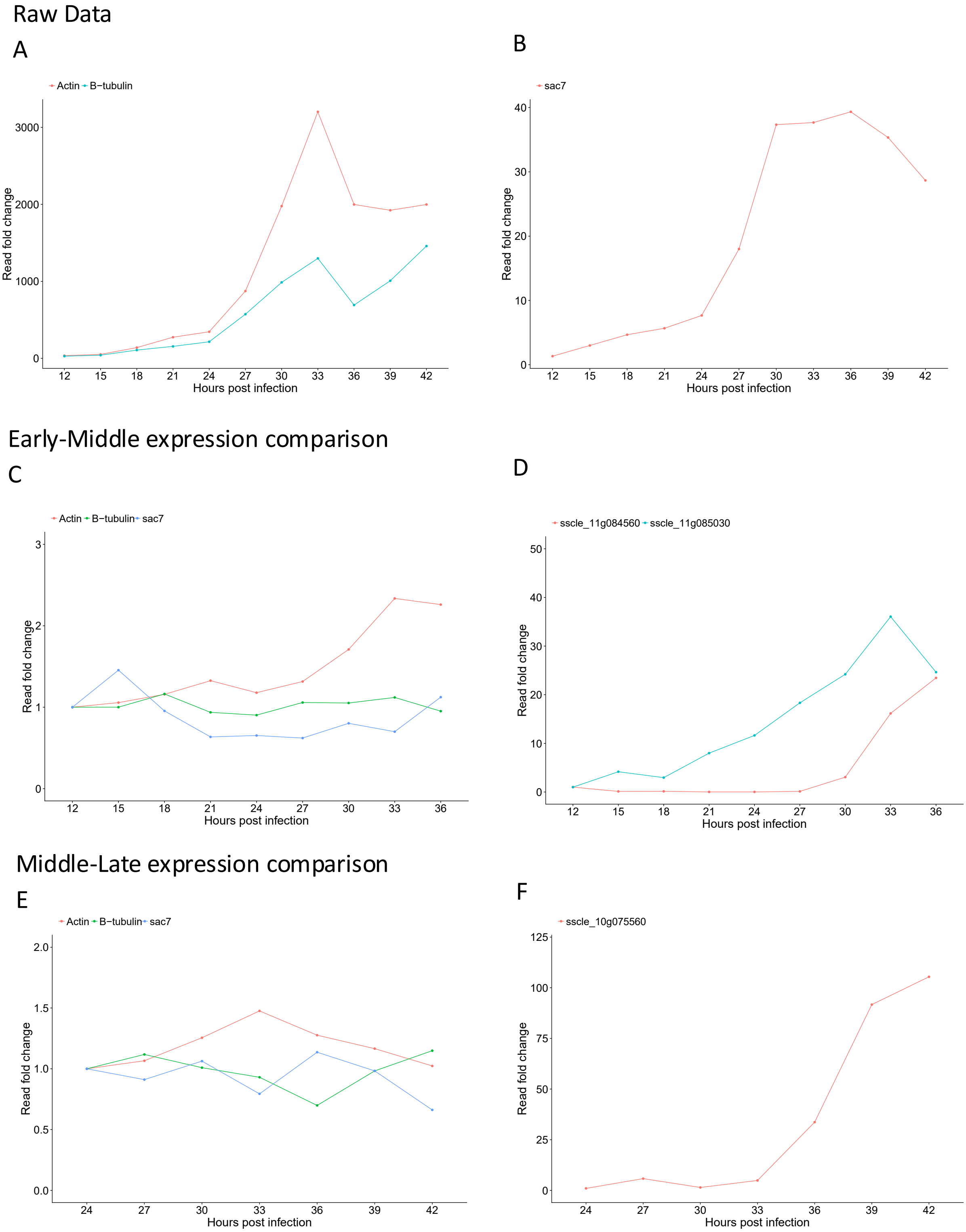


**Supplementary Figure 2: Validation of normalisation approach.** Expression of three *S. sclerotiorum* housekeeping genes before and after data normalisation for increasing pathogen read count during the time series. (A) Raw expression profiles of the housekeeping genes *actin*, *tubulin* and (B) *sac7* before size factoring normalisation. (C) Expression profiles of the housekeeping genes following early-to-middle (E-M) time point (12-36 hpi) normalisation. (D) The profile of two E-M differentially expressed *S. sclerotiorum* genes, sscl_11g084560 and sscle_11g085030, after the normalisation process. (E) Expression profiles of the housekeeping genes following middle-to-late (M-L) time point (24-42 hpi) normalisation. (F) The profile of a M-L differentially expressed *S. sclerotiorum* gene, sscle_10g075560, after the normalisation process.

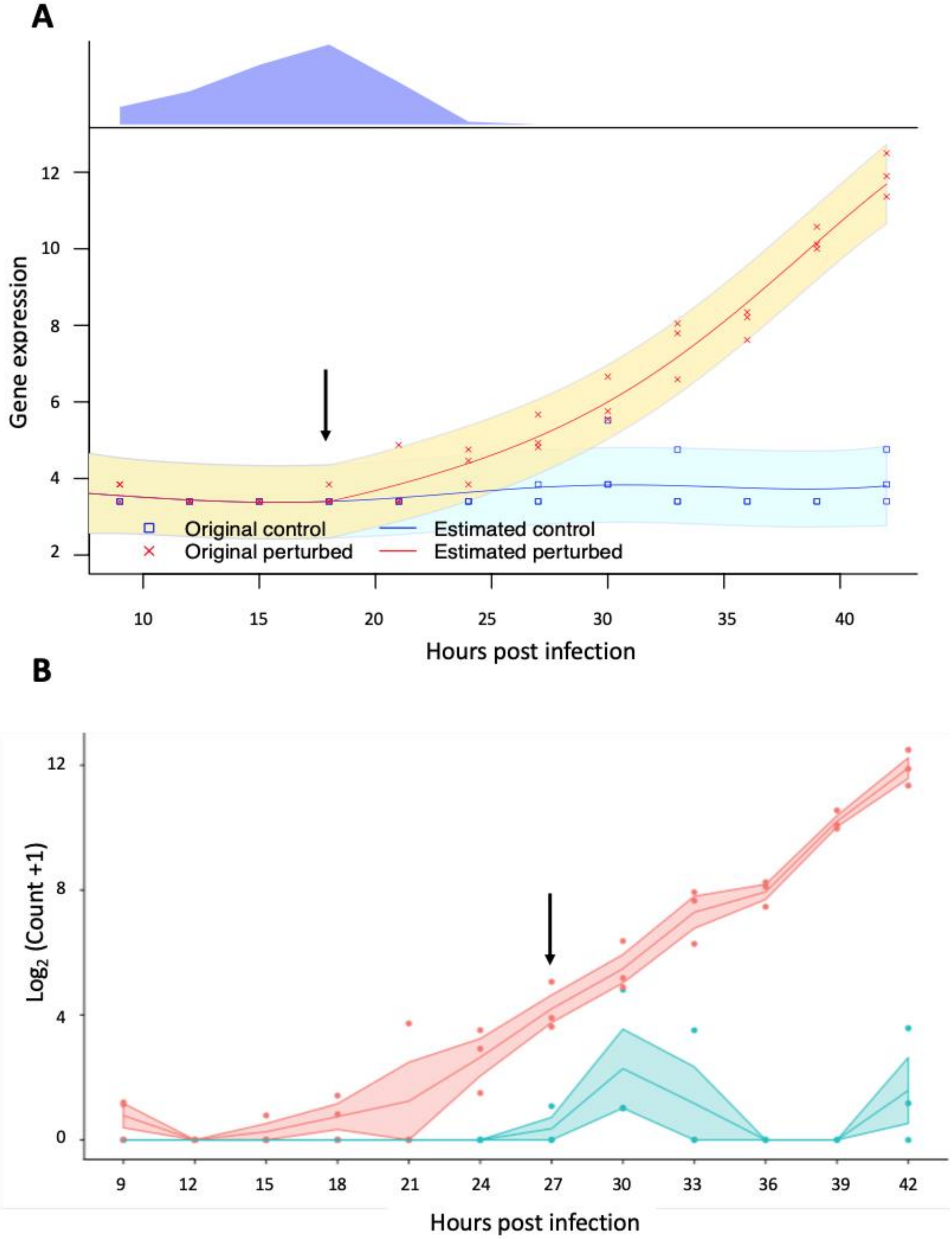


**Supp Figure 3: Example of the difference between time of perturbation and TOFDE**. *Lsat_1_v5_gn_1_60080* has a time of initial perturbation identified by DETime of 18 hours post infection and a time first differential expression (TOFDE) identified by limma voom to be 27 hours post infection as indicated by the arrows. (A) The DETime profile, showing the posterior distribution of inferred perturbation time points at the top, with the Gaussian Regression of the gene expression data below. Estimated perturbed refers to the maximum of posterior estimate of the data. Blue indicates mock treatment and red indicates *S. sclerotiorum* infected. (B) Gene expression over time shown as log2 size factored gene count data +1. Dots indicate biological replicates, with the mean ± standard error shown as coloured band. Blue indicates mock treatment and red indicates *S. sclerotiorum* infected.

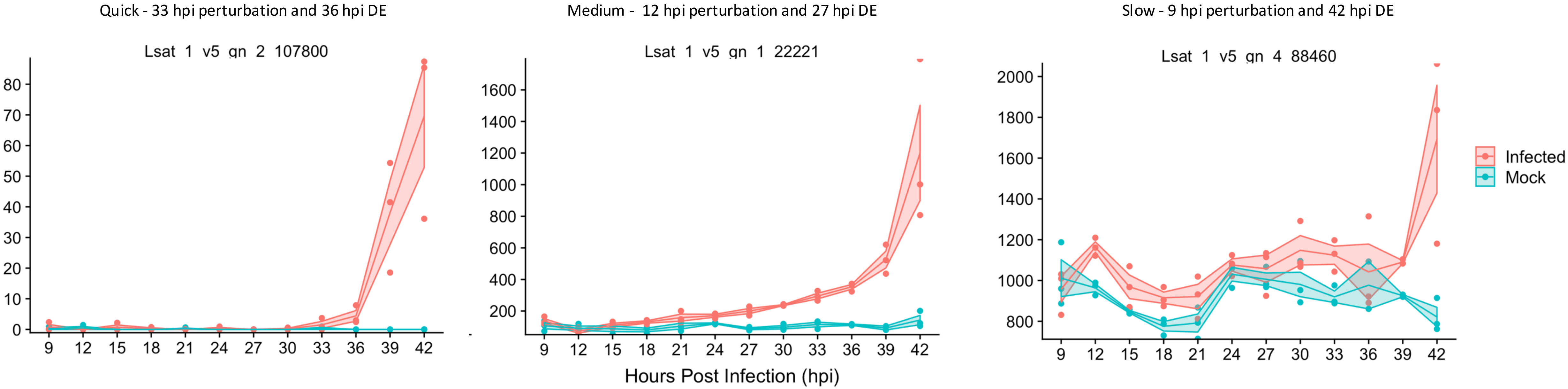


**Supplementary Figure 4: Differentially expressed lettuce genes exhibiting varying rates of change in expression during infection. Examples of genes with 3, 15 and 39 hours between the i**nitial time of perturbation (hours post infection) as determined by DETime and time of first significant differential expression between mock and inoculated plants (hours post infection).

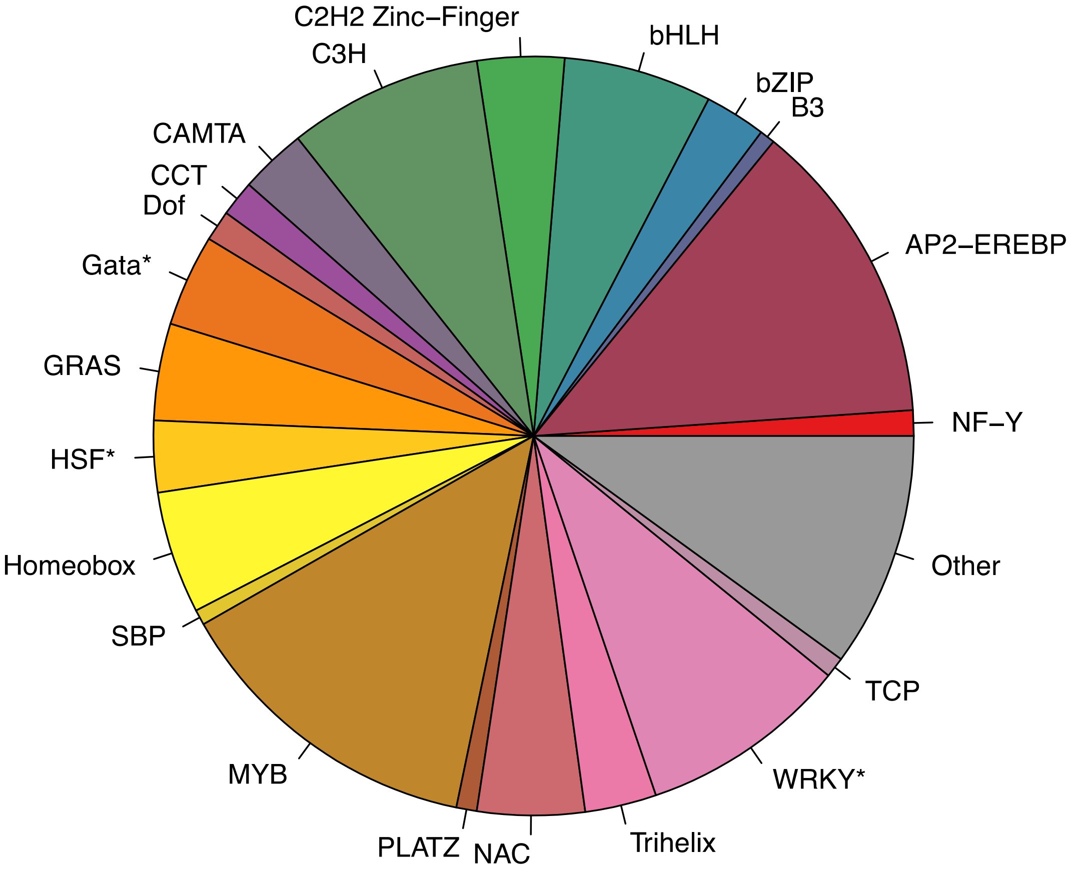


**Supplementary Figure 5: Lettuce transcription factors differentially expressed in response to *S. sclerotiorum* infection classified into families.** * denotes significantly over-represented transcription factor families $p \leq 0.05$. Category ‘Other’ includes Alfin-like, ARID, AtRKD, BBR/BPc, BZR, E2F-DP, EIL, FAR, GRF, MADs, MIZ, NLP, Orphan, Ovate, PHD, TGA, TUB and YABBY transcription factor families.

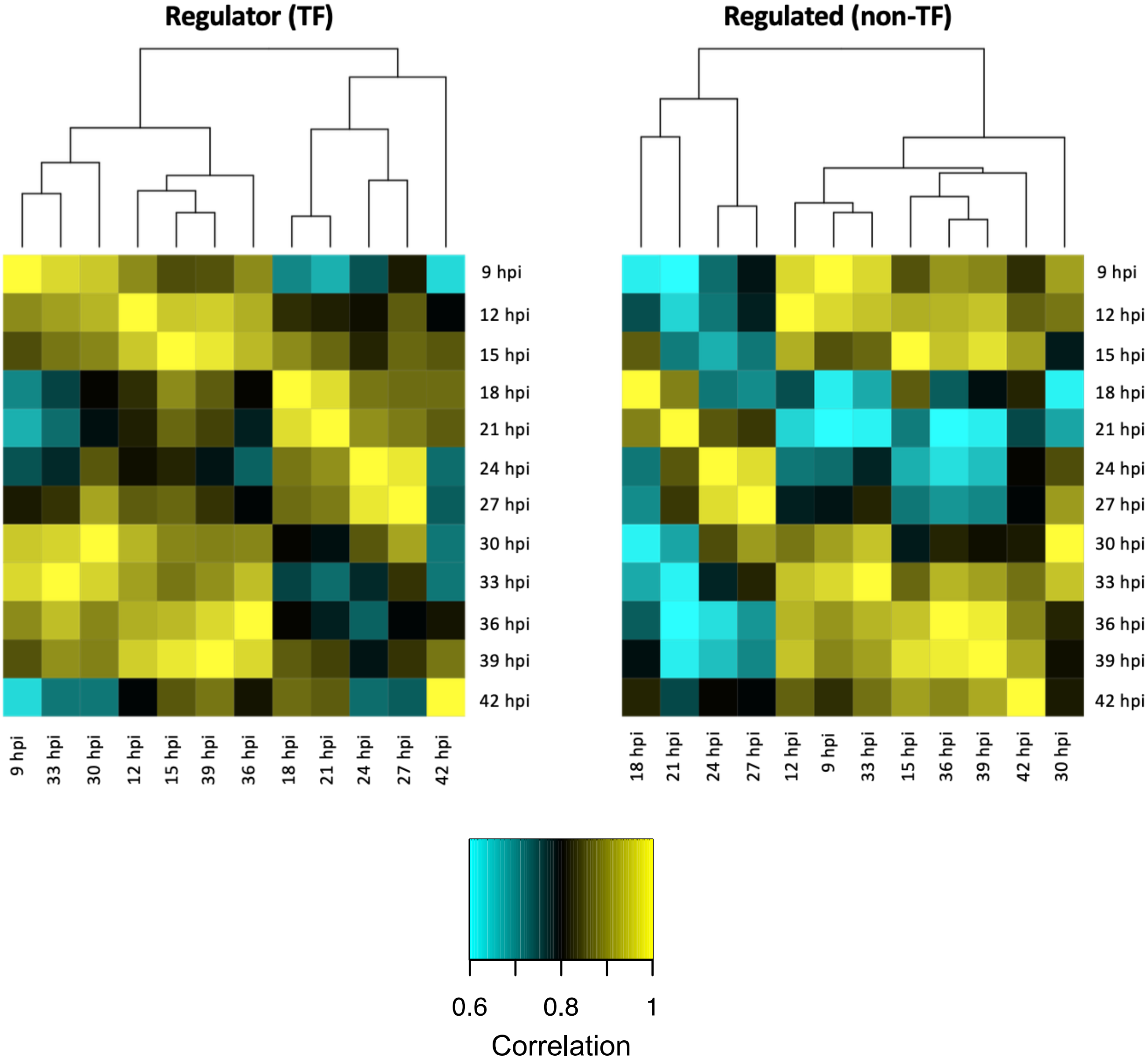


**Supplementary Figure 6:** Lack of phases in downregulated DELGs. Down-regulated DELGs were split into transcription factor (regulator) and non-TF (regulated) groups. A Pearson’s correlation matrix was generated between all pairs of time points using gene transcription counts. Hierarchical clustering of the correlation matrices is shown, with blue indicating low correlation and yellow a high correlation. Time is shown in hours post inoculation (hpi).
